# Systematic enhancer relocation reveals the impact of genomic context on regulatory activity

**DOI:** 10.64898/2026.12.10.772896

**Authors:** Martijn Verkuilen, Vinícius H. Franceschini-Santos, Bas van Steensel

## Abstract

The expression of many mammalian genes depends on distal enhancers. The mechanisms that restrict enhancer activity to specific target genes within complex genomic regions remain poorly understood. Here, we relocated two enhancers to more than one thousand alternative positions within the gene-dense mouse *Nanog* locus to investigate how enhancer position shapes regulatory outcomes. The resulting high-resolution functional maps reveal that a strong enhancer can activate the *Nanog* promoter over several tens of kilobases, but in patterns that differ strongly between up- and downstream positions. A different, weaker enhancer yielded a highly similar landscape, as did the use of an alternative promoter reporter. This landscape is largely explained by 3D chromatin contacts as driven by a combination of distance-dependent decay, CTCF binding sites and cohesin, but not by detected focal contacts among other regulatory elements in the locus. Furthermore, we found that promoters differ substantially in their responsiveness to enhancer activation. Finally, insertions in other genomic loci demonstrate that an enhancer can trigger erasure of H3K27me3 heterochromatin over tens to hundreds of kilobases. Together, these results provide insights into the extensive interplay between enhancers and their genomic environment.

## INTRODUCTION

It has been estimated that human and mouse genomes harbor more than one million enhancers ^1,2^. A remarkable feature of enhancers is that they can be located upstream, downstream or within their target gene, and can act over long distances ^3-5^. Most enhancers are in fact located far from their target promoter, with a median distance of ∼25 kb ^6,7^ and with examples known of distances larger than 1 Mb ^3^. This perplexing range and diversity of locations raises the question: how important is the precise position of enhancers for their function?

To answer this question, a useful approach is to experimentally alter the position of the enhancer and study the effects on the surrounding genes. Here, we consider two key aspects: (1) how does the position of the enhancer affect the transcriptional output of its target gene(s); and (2) how does the position contribute to the selectivity of the enhancer for its target gene(s)?

Recent studies have begun to study the first aspect by systematically altering the spacing of enhancer-promoter pairs, inserted in the genomes of mouse or human cells ^8-12^. This indicated that enhancers typically activate a promoter with a monotonic distance-decay function that extends up to ∼50-100 kb, somewhat depending on the strength of the enhancer; beyond this distance the effect on promoter activity is negligible. However, in these studies, the tested enhancers and promoters were inserted ectopically in “neutral” genomic loci that lacked sequence or chromatin features that could potentially affect enhancer reach. These analyses thus provided estimates of the default enhancer reach, but did not determine this reach in a genomic locus where the enhancer naturally resides and operates.

The search space of enhancers is in part defined by topologically associated domains (TADs), which are self-interacting chromatin domains of tens to hundreds of kilobases ^13,14^. Most functional enhancer–promoter pairs are located within the same TAD, and disruption of TADs can lead to aberrant regulation (reviewed in ^5,15,16^). An example is the mouse *Sox2* locus, where a single gene is strongly activated by one large distal enhancer. Here, massive insertion of promoter reporters and systematic genetic perturbations revealed that the reach of the enhancer does not follow a simple monotonic decay function, but instead largely matches the TAD structure and is controlled by multiple elements throughout the region ^17-20^. It is not known whether the same holds in gene-dense TADs with many promoters and enhancers, where functional enhancer – promoter interactions may depend even more on precise positioning.

Studies of individual multi-gene loci, particularly in *Drosophila*, have documented that enhancers can selectively activate certain promoters and bypass others ^15,16,21,22^. In part this may be due to intrinsic differences in enhancer–promoter compatibility, or due to different degrees of responsiveness of promoters to activation by enhancers ^23-26^. Promoters may also compete for a shared enhancer ^17,27,28^. However, it is less clear how the precise position of enhancers contributes to this specificity.

Here, we investigated in detail how both the *level* and the *specificity* of gene activation depend on the position of enhancers in the native genomic context. We studied this in a ∼600 kb gene-dense TAD surrounding the *Nanog* gene in mouse embryonic stem cells (mESCs). We substantially optimized a previously reported transposon-mediated “hopping” technology ^8,17,29-31^ and applied it to relocate two native enhancers to hundreds of alternative positions across the TAD, probing the impact of each integration on the expression of the *Nanog* gene. This revealed an intricate activation landscape that appears to be modulated extensively by the local genome architecture. For 15 selected enhancer positions, we also measured the effect on six other genes in the region, revealing that promoter responsiveness varied considerably regardless of enhancer proximity. Finally, we characterized several enhancer integrations elsewhere in the genome that show long-range effects on gene activity and cause surprising erasure of large H3K27me3-marked heterochromatin domains. Together, the results provide highly detailed new views on the interplay between enhancers, gene regulation, and the local genomic landscape.

## RESULTS

### Large-scale relocation of the −5SE enhancer across the *Nanog* TAD

The *Nanog* gene, which encodes a pluripotency transcription factor, resides in a ∼600 kb TAD alongside 12 other protein-coding genes with diverse expression patterns (Figure 1a). Previous studies have identified a potent enhancer situated approximately 5 kb upstream of the *Nanog* transcription start site, referred to as the −5 super-enhancer (−5SE), as the primary driver of *Nanog* transcription, accounting for more than 90% of its expression ^32-34^.

**Figure 1.**
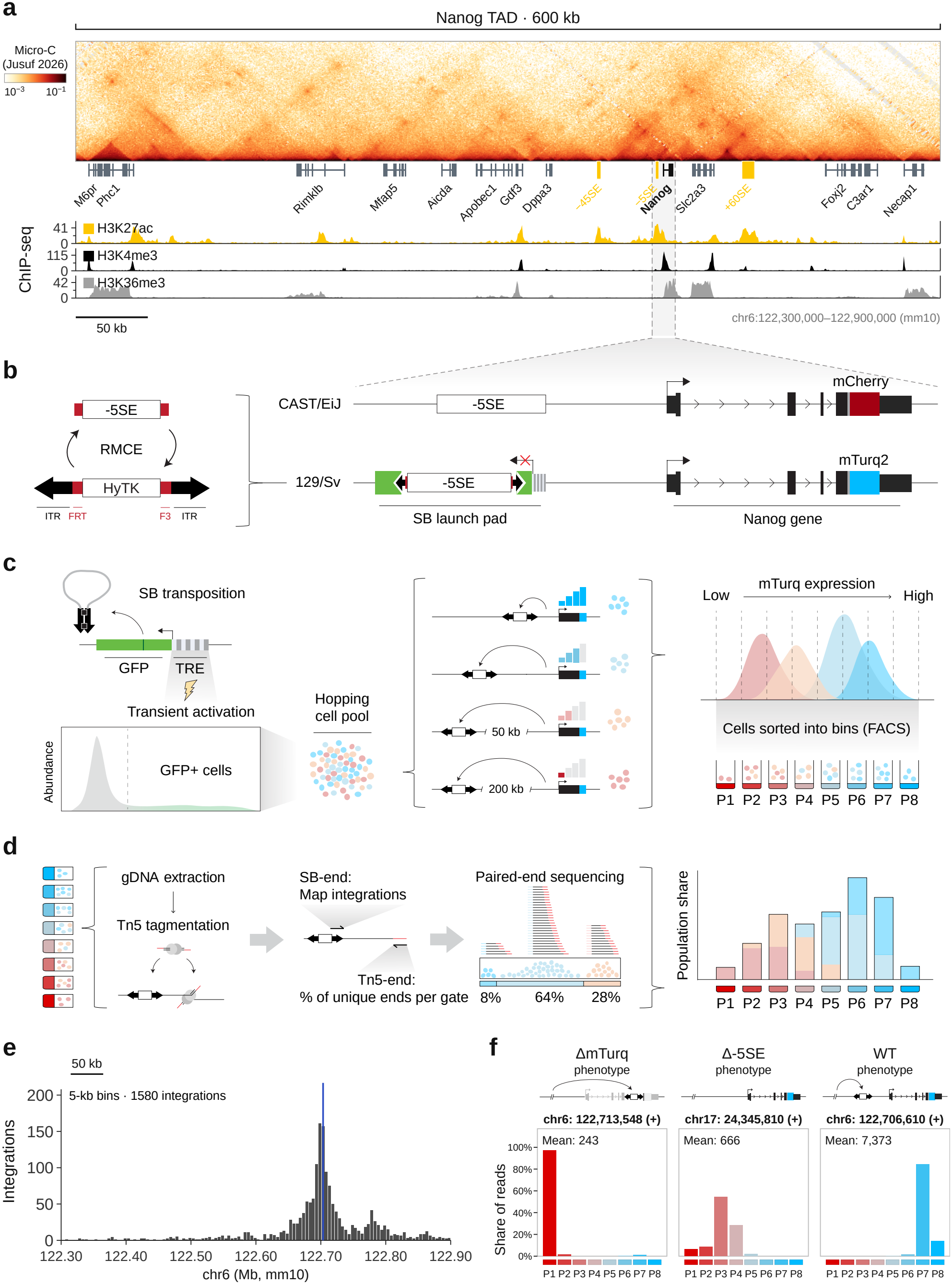
High-throughput local transposition of the −5SE element. (**a**) Overview of the *Nanog* TAD, with (top to bottom) Micro-C contact map (data from ^41^); positions of protein-coding genes and the −45SE, −5SE and +60SE enhancers; ChIP-seq tracks of H3K27ac, H3K4me3 and H3K36me3 (data from ^42,43^). (**b**) SB launch site design. The endogenous −5SE was deleted on the *129* allele and reinserted as SB transposon cargo via a HyTK recombination cassette. The SB disrupts an inducible split-GFP reporter. *Nanog* genes are tagged with P2A-mCherry (CAST/EiJ allele) and P2A-mTurq2 (129/Sv allele). (**c**) Transposition and sorting strategy. SB is excised upon transient transposase expression, restoring the split-GFP reading frame. This reporter, driven by a Tet-response element, was transiently induced to enrich for cells with transposition events (hopping cell pool). After expansion, cells were sorted into eight bins based on mTurq2 fluorescence. (**d**) Strategy for identifying −5SE integration sites and deriving integration-specific fluorescence scores. Genomic DNA from each bin was subjected to Tn5 tagmentation. Fragments containing an SB end were PCR-amplified and sequenced. In paired-end reads, the SB end identified the integration site, whereas the paired Tn5 end represented a unique tagmentation event. For each integration, the abundance of an integration in a bin was calculated as its number of unique Tn5 ends divided by the number of unique Tn5 ends of all integrations in that bin (for example, 8, 64 and 28 of 100 ends for three integrations in the bin shown), and weighted by the fraction of the total hopping pool represented by that bin. A fluorescence score (the weighted mean of the bin fluorescence; the ‘Mean’ shown in f), was derived from the weighted distribution across all eight bins. Panels c and d are schematics. (**e**) Distribution of SB integrations across the Nanog TAD (5-kb bins; 1,580 integrations; the blue line marks the SB launch site), compiled from six hopping experiments (see Methods). An integration found in more than one pool is counted once per pool. (**f**) Distribution of tagmentation reads across the eight bins for three representative integrations: one that disrupts the *Nanog-mTurq2* reading frame (ΔmTurq phenotype), one outside the Nanog TAD (Δ−5SE phenotype) and one at the native position of the −5SE (WT phenotype). The mean fluorescence score is indicated for each plot.

Despite its substantial regulatory activity and relative proximity to other genes in the TAD, the −5SE appears to be highly selective for *Nanog* regulation, as demonstrated by studies in which deletion of the element or siRNA-mediated suppression of −5SE enhancer RNA (eRNA) specifically reduced *Nanog* expression ^33,35^. However, it is unclear whether this specificity stems from constraints by the local chromatin environment, or that it reflects selective compatibility with the *Nanog* promoter over other nearby promoters. Moreover, the −5SE is positioned very close to the *Nanog* promoter, compared to many other pluripotency-associated enhancers that regulate their target genes from larger distances (>50 kb) ^36-38^. This raises the question whether such proximity is required for consistent transcriptional activation of *Nanog*, for example because the −5SE may inherently be a short-range enhancer.

To investigate the impact of the location of this enhancer on its function, we set out to re-locate the −5SE to hundreds of new positions throughout the *Nanog* TAD using the sleeping beauty (SB) transposon. SB operates through a cut-and-paste transposition mechanism in which the cognate SB transposase excises a DNA element flanked by inverted terminal repeats (ITRs) and reinserts it with a strong bias toward nearby genomic sites. We adapted a SB-based “local hopping” strategy ^17^ that relied on fluorescence-based sorting of SB re-integrations followed by tagmentation mapping to identify genomic positions associated with strong regulatory activity. We modified this method to enable selection for transposition events, and we implemented a new approach to measure the expression level for individual integrations with high precision, as described below.

To implement this system, we generated an F1 hybrid mouse embryonic stem cell (mESC) line (129/Sv × CAST/EiJ) in which the −5SE on the 129/Sv allele was deleted and replaced by a SB transposon carrying a HyTK selection cassette (Figure 1b). Because we found that some cargos of SB strongly reduce its transposition efficiency ^39^, we placed the transposon in the middle of a GFP coding sequence, such that excision by SB transposase restores the GFP reading frame ^8^. This enabled us to select cells with transposition events by sorting based on GFP fluorescence (Figure 1b-c). To minimize unintended effects on local gene regulation, the GFP reporter was placed under a tetracycline-responsive element (TRE) promoter, which remains virtually inactive unless induced by the tetracycline-transactivator (tTA) ^40^.

We then reintroduced the deleted −5SE sequence into the SB transposon as cargo through Recombination-Mediated Cassette Exchange (RMCE) (Figure 1b). To enable fluorescence-based quantitative measurements of *Nanog* expression, we tagged this gene on both alleles with mTurq2 (*129/Sv*) and mCherry (*CAST/EiJ*), linked via a self-cleaving P2A peptide sequence (Figure 1b).

After transient expression of the SB transposase in this cell line and subsequent tTA induction to transiently activate the GFP gene, we selected cells expressing the reconstituted GFP by Fluorescence-Activated Cell Sorting (FACS) (Figure 1c; Figure S4a). Although the low proportion of GFP^+^ cells prior to selection (0.05%) indicates a poor mobilization rate of the SB transposon and its enhancer cargo, selection by FACS enabled the recovery of pools comprising thousands of cells in which transposition had occurred.

We expanded the selected cell pool for one week, so that each unique enhancer integration was represented by multiple cells within the total population. We then re-sorted this cell pool into eight bins based on mTurq fluorescence intensity, covering the full range of Nanog-mTurq expression (Figure 1c; Figure S4b). Because of intrinsic cell-to-cell heterogeneity in expression, cells carrying the same integration may appear across multiple bins to some degree.

To map enhancer insertion sites in sorted cells, we employed a Tn5-based tagmentation protocol coupled with paired-end sequencing ^44^ (Figure 1d). In this approach, Tn5 randomly inserts PCR adapters into genomic DNA, which are then paired with an adapter on the SB transposon to amplify the flanking sequence. Reads originating from the SB arm were used to identify the precise genomic integration site, while the corresponding paired-end read from the Tn5 end marked a unique tagmentation event. Each unique tagmented end corresponds to an individual cell, allowing the number of unique ends found per integration site to serve as a proxy for the number of cells carrying that integration in each sorted bin. By capturing the distribution of unique tagmented ends per integration across all bins, we derived fluorescence scores that accurately reflect the regulatory impact of each enhancer position, enabling mapping of enhancer function within the locus at high resolution. With this approach, we mapped and scored 1,096 unique enhancer positions across three independent hopping pools, of which 386 were located in the *Nanog* locus (Figure 2a). Figure 1e maps the combined integration calls (n = 1,580) of all hopping pools in this study, showing where integrations landed across the *Nanog* TAD). As expected, the local density of integrations varies with distance to the launch site; while this affects the local resolution of the data across the TAD, we emphasize that this does not affect the precision of the estimated enhancer activity of each individual integration.

**Figure 2.**
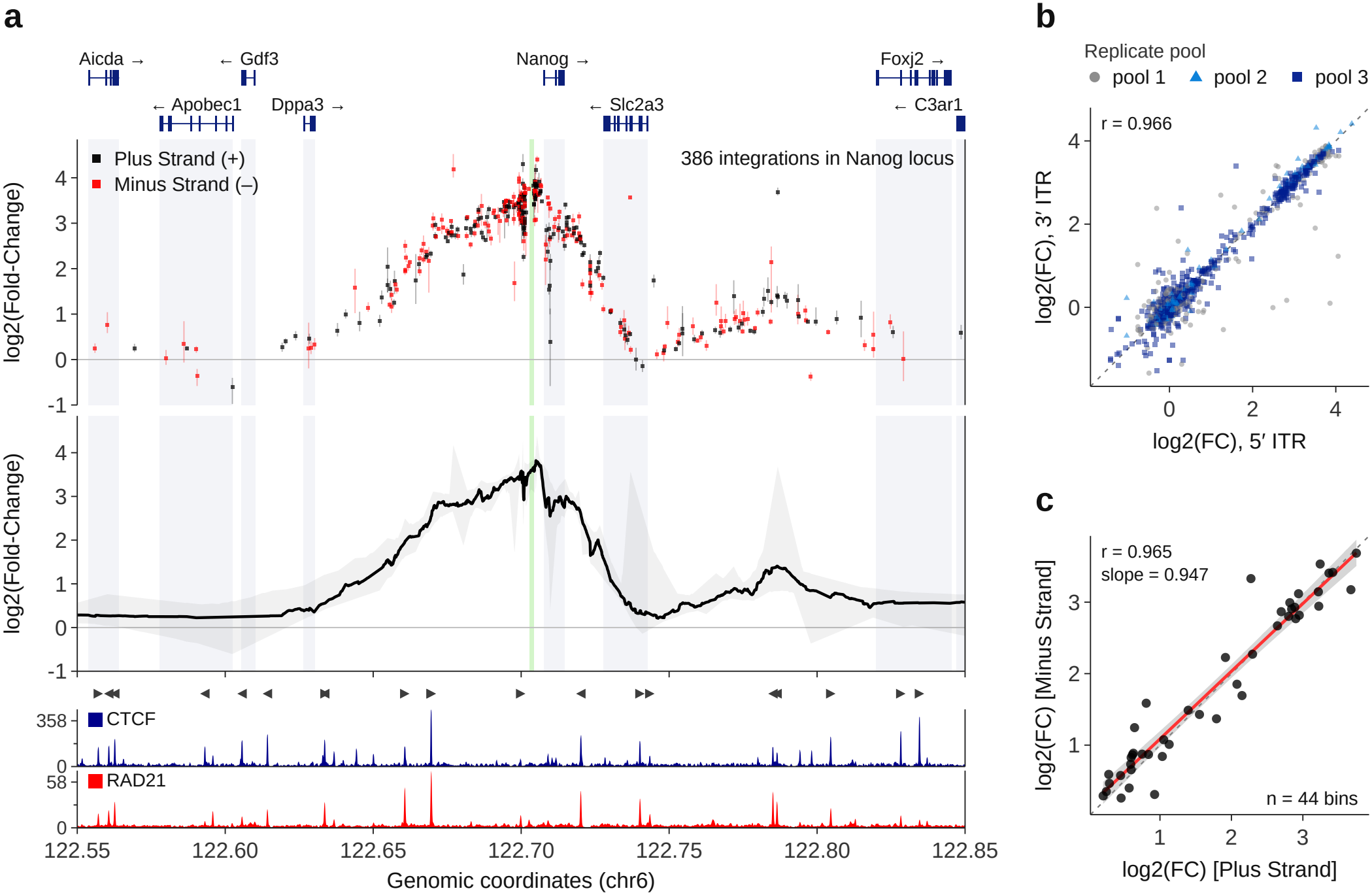
Systematic mapping of −5SE enhancer activity across the *Nanog* TAD. (**a**) Upper panel: Activation of *Nanog-mTurq2* by 386 individual −5SE integrations, calculated as the log_2_ fold-change over the median score of 710 integrations outside the *Nanog* TAD. Data are combined from three independent experiments. Black: + strand integrations (same orientation as endogenous −5SE); red: - strand integrations. Error bars represent 95% confidence intervals (see Methods). Integrations in the 5′ UTR and exons of *Nanog* were left out because they disrupt Nanog-P2A-mTurq2 protein expression. Middle panel: Line representing the median of 1,000 linear interpolations through randomly resampled subsets of the integrations; band indicates 2.5–97.5% quantiles. Shaded regions indicate gene bodies. The green shade marks the SB launch site from which the −5SE was mobilized. Lower composite panel: CTCF-binding sites (CBSs; triangles denote motif orientation) and CTCF and RAD21 ChIP-seq in wild-type mESCs (data from ^17,45^). (**b**) Technical reproducibility of the fluorescence score: two independent library preparations were prepared from the same sorted cells, amplified from either the 5′ and the 3′ inverted terminal repeats (ITRs) of the SB transposon. For 983 integrations that could be mapped from both ITRs, the fluorescence scores calculated from the 5′ ITR reads is plotted against those from the 3′ ITR reads; shown as the log_2_ fold-change over the baseline; r, Pearson correlation; dotted line, y = x). Colors and shapes mark the three replicate pools. (**c**) *Nanog* activation by −5SE integrations in + versus - orientation at matched positions, per 3kb bin (44 bins containing integrations in both orientations). Red line: linear fit with 95% confidence interval; *r:* Pearson correlation coefficient.

We initially checked integration events with predictable effects on *Nanog* expression. First, as expected, −5SE re-integrations that disrupted the Nanog-mTurq reading frame caused a near-complete loss of fluorescence (Figure 1f, left). We attribute the very weak remaining signal to background autofluorescence. Second, integrations located outside the *Nanog* TAD or on other chromosomes showed a baseline level of Nanog expression (Figure 1f, middle). Third, integrations located between the launch site and the *Nanog* promoter showed high Nanog-mTurq expression by the −5SE, resembling its wild-type effect (Figure 1f, right). Although some of these insertions were positioned closer to the *Nanog* transcription start site than the native configuration, it has previously been shown that deletion of the intervening region between *Nanog* and the −5SE has no apparent effect on expression ^34^. Comparison of these groups indicated that the −5SE enhances *Nanog* expression by approximately 12-fold, consistent with previous reports ^33,34^.

### Position-dependence of −5SE-mediated activation of *Nanog* expression

Next, we used the fluorescence scores of individual integrations to generate a high-resolution map of how the exact position of the −5SE element affects *Nanog* regulation. The bootstrap intervals of the individual integrations are generally narrow (Figure 2a). As a test of technical reproducibility, the scores calculated separately from the 5′ and the 3′ ITR libraries, two independent library preparations from the same sorted cells, agreed closely (Figure 2b; r = 0.966, n = 983 integrations mapped from both ITRs). The map showed an overall decline of enhancer activity with increasing genomic distance from the *Nanog* promoter. Integrations ∼20–40 kb upstream of the promoter retained approximately half of the activity compared to the endogenous enhancer position. At more distal upstream positions, enhancer activity further declined, reaching ∼10% of wild-type levels at ∼70 kb. Further upstream, activation of the *Nanog* promoter was negligible. Remarkably, downstream integrations exhibited a steeper distance-dependent decay than upstream, until enhancer activity was no longer detectable ∼35 kb downstream of the promoter (Figure 2a). Moreover, a second “hill” of moderate regulatory activity occurred ∼50–120 kb downstream of *Nanog*. These results contrast with an earlier study in which an enhancer was inserted around a promoter in an otherwise “neutral” genomic locus ^8^. In that study the activation pattern was virtually symmetrical upstream and downstream of the promoter and declined monotonically over >100 kb on each side. Below we will explore genomic features that may explain these differences, as well as finer details in the mapped landscape of the *Nanog* TAD.

The orientation of SB insertions is random, resulting in both forward and reverse enhancer integrations. Splitting the data by orientation shows highly similar landscapes (Figure 2a, top plot). Averaging the fluorescence scores across 3 kb bins underscored that the expression level was virtually identical between orientations throughout the locus (r = 0.965, slope = 0.947) (Figure 2c). Thus, the regulatory effect of the −5SE on *Nanog* is indistinguishable between the two orientations.

### A weaker enhancer yields a similar but scaled activation landscape

In the simplest models of enhancer action, enhancer strength and enhancer-promoter communication are separable properties. Under this framework, changing the strength of an enhancer should alter the magnitude of promoter activation without substantially changing its dependence on genomic position; a weaker enhancer would produce a scaled version of the activation landscape observed for a stronger enhancer. To test this, we repeated the hopping experiments with the 411-bp active core of the −45SE, another enhancer of *Nanog* that is located 45 kb upstream. From its native position, this enhancer is known to boost *Nanog* expression by 2-fold in mESCs ^33^. Compared to the −5SE, it is associated with lower levels of enhancer-associated activity markers, including H3K27ac and P300 ^46^, suggesting that it has lower activation potential than the −5SE. Using RMCE, we placed the −45SE in the SB launch site upstream of the *Nanog* promoter, while retaining the endogenous copy of the −45SE at its native position. In the launch site, the −45SE increased *Nanog* expression 4.6-fold over promoter-only baseline; this is 2.4-fold less than the activation by the −5SE at the same position (Figure 3a). Next, we induced SB hopping to relocate the −45SE. We used the GFP reporter to select more than 25,000 cells in which the −45SE was mobilized, and measured the resulting *Nanog* expression using the sort-seq method ^17,47^ as described above. In total, we mapped 2,572 unique positions genome-wide, of which 885 had been reinserted locally in the *Nanog* TAD. The results show that the activation landscape of the −45SE was strikingly similar to that of the −5SE (Figure 3b). Despite its lower overall activity, the −45SE reproduced most of the major features of the −5SE spatial activation landscape, including the distinct distance-decay slopes up- and downstream of the Nanog promoter, and the modest second ‘hill’ between *Slc2a3* and *Foxj2*. Quantitative analysis underscores the strong correlation between the two enhancers in matching positions across the entire TAD (Figure 3c; Pearson’s r = 0.95). Thus, the two enhancers exhibit very similar position dependencies, even though they consist of different sequences and differ in their intrinsic activity.

**Figure 3.**
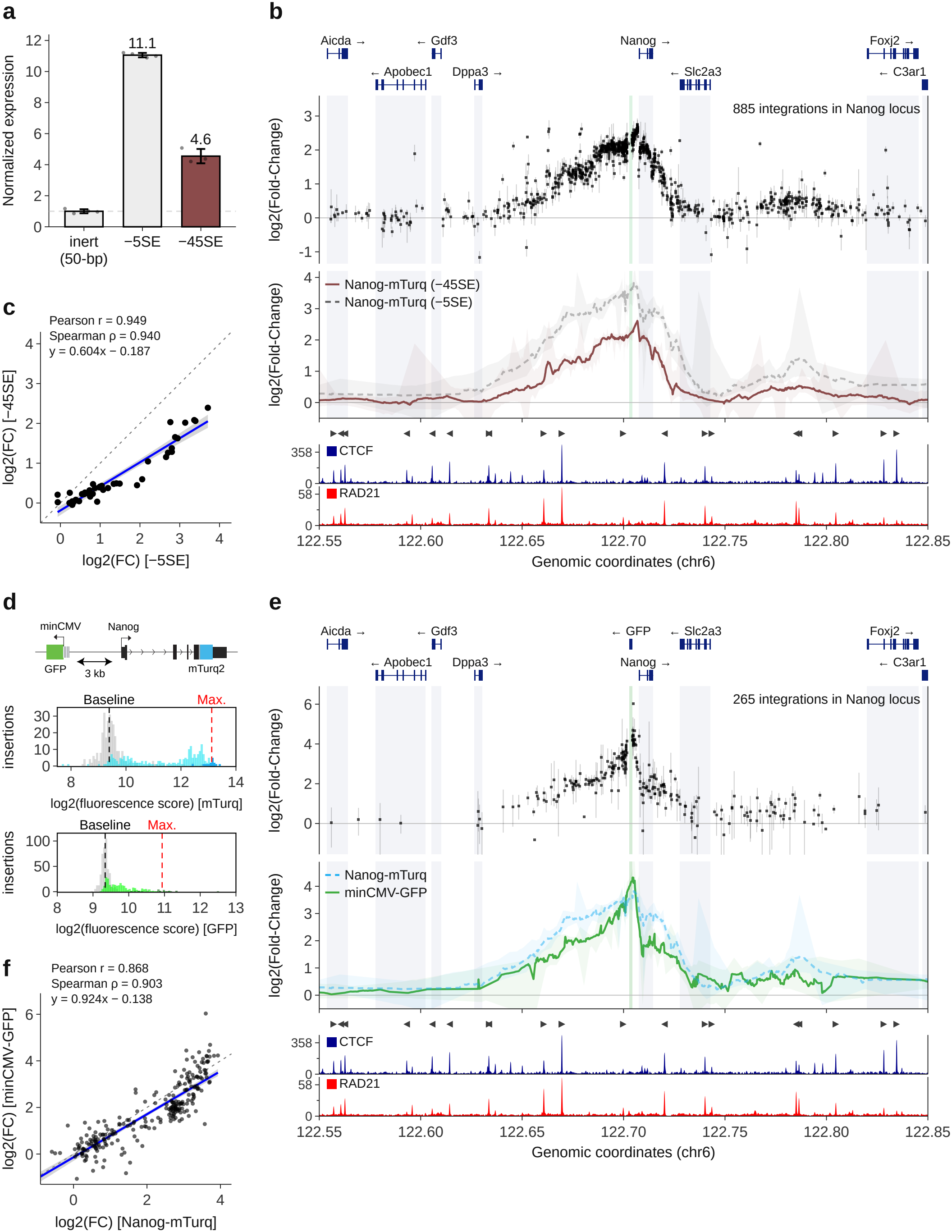
Similar landscape obtained with a different enhancer and promoter. (**a**) Activation of Nanog-mTurq2 expression (fluorescence) by the −5SE or the −45SE relative to an inert sequence (Δ−5SE phenotype) at the SB launch pad (Figure 1b). Bars indicate mean ± SD of independent clones (n = 3 for −5SE and −45SE, n = 4 for the inert sequence). (**b**) Effect of −45SE integration position on *Nanog-P2A-mTurq2* expression for 1,132 integrations in 885 unique positions (data from three replicate pools); normalized against integrations outside of the *Nanog* TAD (n = 1,687) and plotted as in Figure 2a. Dashed line: −5SE data from Figure 2a. (**c**) Comparison of *Nanog* activation levels by the −45SE or −5SE at similar positions, per 5 kb bin (n = 41 matched bins). (**d**) Diagram showing *minCMV-GFP* located 3 kb upstream of *Nanog-P2A-mTurq2*. Below, histograms of fluorescence scores of individual integrations from a hopping pool (top panel: mTurq2; corresponding to Figure 2a; bottom panel: GFP). Integrations inside the *Nanog* TAD are colored (green for GFP, turquoise for mTurq2); integrations elsewhere in the genome are gray. Dashed lines mark the baseline expression in the absence of the −5SE (black) and the maximum expression driven by the −5SE (red; median of all integrations located between the *Nanog* and *minCMV* promoters). (**e**) Effect of −5SE position on *minCMV-GFP* activation for 265 integrations in the *Nanog* TAD relative to the median of the integrations elsewhere in the genome (n = 470), plotted as in Figure 2a. Background correction is described in Figure S1 and Methods. In the lower panel, green line shows *minCMV-GFP* activation; blue dashed line shows *Nanog-P2A-mTurq2* activation (from Figure 2a) for comparison. (**f**) Activation of *minCMV-GFP* versus *Nanog-P2A-mTurq2*, measured for the same individual −5SE integrations through independent sorts of the same hopping pool (n = 249). Blue line shows linear fit with 95% confidence interval; dashed line shows y = x.

### A different promoter yields a similar activation landscape

Next, we asked whether a different promoter as respondent to −5SE would yield the same landscape. For this we measured the effects of the same enhancer on the minCMV promoter in the GFP transposition reporter, positioned only ∼3 kb from the *Nanog* promoter (Figure 3d, top panel). Although this reporter gene was originally intended solely to select cells in which the enhancer-carrying transposon had been mobilized, and was expected to remain inactive unless induced by the transiently expressed tTA, we nonetheless detected variable levels of GFP activity within the −5SE hopping cell pool. This indicated that this minimal promoter was also susceptible to enhancer-based regulation. We took advantage of this property to study the position dependency of the effects of the −5SE on a non-natural promoter. We thus re-measured one of the replicate −5SE hopping pools, this time sorting into six bins of GFP expression (see Methods). This yielded measurements for 743 unique positions, of which 270 were in the *Nanog* TAD.

Because minCMV-GFP fluorescence was relatively weak (Figure 3d, bottom panel), the estimated fold-changes were sensitive to the background subtraction. We therefore calibrated this background correction against a series of GFP mRNA measurements (Figure S1; see Methods). Strikingly, the resulting activation landscape strongly resembled that of *Nanog*-*mTurq*, with high concordance between individual integration sites and a shared region of strong enhancer activity (Figure 3e,f): again, the activation levels decayed near-monotonously to baseline over ∼70 kb to the left and ∼35 kb to the right of the reporter. The second “hill” was also detected, albeit very faintly. Thus, the activation landscape is not specific to the *Nanog* promoter.

### Combined default and cohesin-driven 3D folding explains the activation landscape

We hypothesized that chromatin folding of the locus modulates the enhancer’s activation landscape. To test this, we used available high-resolution Region-Capture Micro-C (RCMC) data ^48^ to analyze the relationship between the enhancer activity and pre-existing (i.e., prior to SB hopping) contact frequencies of the *Nanog* promoter with the integration sites (Figure 4a, tracks 1 and 2). This yielded an overall Spearman correlation coefficient ρ = 0.81 (Figure 4b). However, we noticed multiple incongruencies: several prominent peaks and valleys in the RCMC map did not match the enhancer activity pattern, and the “hill” appeared to lack a clear RCMC peak (Figure 4a, tracks 1 and 2).

**Figure 4.**
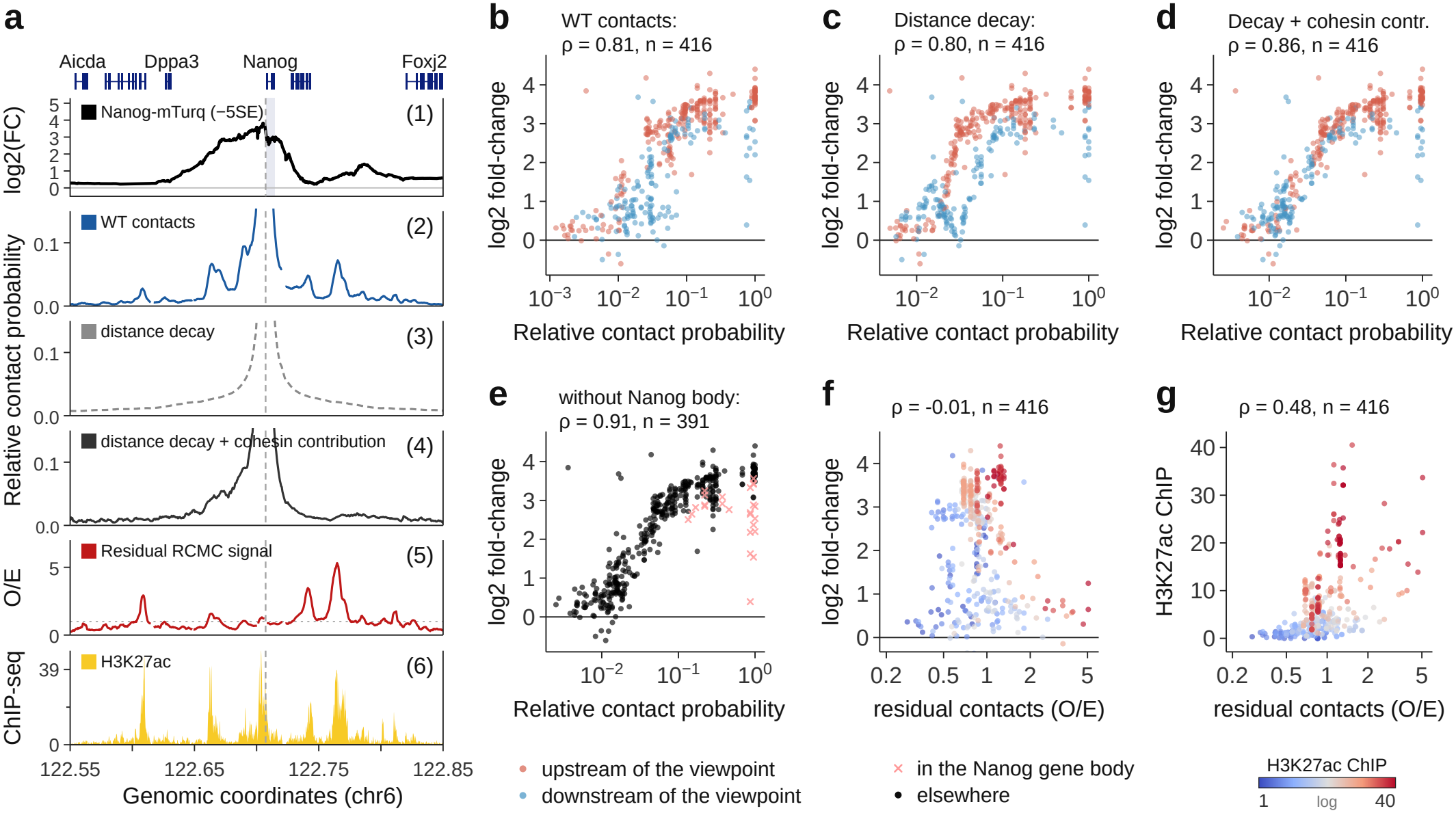
Relationship between 3D genome folding and position-dependent activation. (**a**) Comparison of *Nanog-mTurq2* activation levels (Track 1, data from Figure 2a) with estimated relative contact probabilities along the locus of the *Nanog* promoter (dashed line) according to RCMC (Track 2); inferred default distance decay function (Track 3); distance decay combined with the modulating effect of cohesin on contact probabilities (Track 4); residual contacts not explained by the distance decay function and cohesin effects, expressed as observed/expected (O/E) contacts in RAD21-depleted (IAA) cells (Track 5). The decomposition of contact probabilities is based on data from ^48^, see Methods. Track 6 shows H3K27ac ChIP-seq data from ^42^. (**b-g**) Measured Nanog activation at each −5SE integration plotted against the relative contact probabilities of the *Nanog* promoter and the integration position as calculated in Track 2 (b), Track 3 (c), Track 4 (d–e) and Track 5 (f). Contact probability is the contact in the 500-bp bin of the integration (smoothed over a 3.5-kb window) relative to the contact 2 kb from the Nanog promoter. Red dots in (b–d, f–g) mark integration sites upstream of the Nanog gene; blue, downstream. ρ, Spearman correlation; n, integrations (an integration found in more than one pool counts once per pool). In (e), pink crosses mark integrations inside the *Nanog* gene body; these were excluded in the calculation of ρ in this panel.

To understand the source of these incongruencies, we computationally decomposed the RCMC contact map into three components: (1) the “default” genome-wide decay of contact frequency with distance, which is primarily driven by polymer physics ^49,50^; (2) contacts driven by cohesin-mediated loop extrusion ^51-53^; and (3) contacts between putative regulatory elements driven by cohesin-independent interactions such as mediated by transcription factors and the transcription machinery ^54,55^.

We first estimated the default distance decay function from the contact data (Figure 4a, track 3). This function correlated reasonably well with the enhancer activity map (Figure 4c, ρ = 0.80), but it did not capture the upstream/downstream asymmetry, nor the “hill”. We then estimated the contribution of cohesin-mediated loop extrusion from RCMC data from mESCs in which the cohesin subunit Rad21 was transiently depleted ^48^ (see Methods). Strikingly, addition of this contribution to the default decay function yielded an increased correlation with the enhancer activity map (Figure 4d, ρ = 0.86), including a substantial part of both the upstream / downstream asymmetry and the “hill” (Figure 4a, track 4). Of the few integrations that deviated from the trend, several were located inside the *Nanog* gene (Figure 4e). Here, the enhancer might cause transcriptional interference, errors in mRNA splicing or processing, or the enhancer itself could be less active when present within a transcribed gene. Excluding this set of integrations raised the correlation further (Figure 4e; ρ = 0.91). We obtained similar results with the −45SE (Figure S2a-d; ρ = 0.84 for distance-decay, 0.86 for regular contact map, 0.89 for differential map, 0.90 excluding integrations in the Nanog gene body).

In contrast, the residual contacts that are not explained by the default distance decay and cohesin activity showed virtually no correlation with the enhancer activity map (Figure 4a, track 5; Figure 4f; ρ = −0.01). These contacts show a remarkable overlap with regions marked by H3K27ac (Figure 4g, ρ = 0.48), which typically marks active regulatory elements such as enhancers (Figure 4a, track 6). We conclude that the activity of the hopped −5SE and −45SE enhancers across the locus is largely explained by the combination of the default distance - contact decay function and the contributions of cohesin, while the additional contacts detected at H3K27ac-rich regions do not explain it.

### Enhancer-proximal CTCF binding sites can extend enhancer reach

Cohesin-mediated loop extrusion is controlled by CTCF binding sites (CBSs) that can act as directional roadblocks ^56-58^. We noticed some fine patterns in the landscape that seemed to match individual CBSs. In particular, for both the −5SE and −45SE, we observed shoulders in the distance-decay curves at 38 kb and 47 kb upstream of the *Nanog* promoter and 12 kb downstream. Furthermore, two CBSs were located near the apex of the −5SE “hill” 78 kb downstream. In each case, these CBSs were oriented towards the promoter and bound by Rad21, a subunit of cohesin (Figure 2a, 3b). These co-occurrences suggest that CBSs may assist nearby integrated enhancers in their interaction with the *Nanog* promoter.

A direct test of this assisting role would require the deletion of these CBSs followed by precise re-mapping of the functional enhancer landscape. Given the seemingly subtle contribution of each individual CBS, this would be a challenging task. Instead, we conducted new hopping experiments in which we added a tandem array of three CBSs to one end of the −5SE, with the CTCF binding motifs pointing towards the enhancer (Figure 5a). Because the smaller −45SE mobilized more efficiently than the full-length −5SE, we chose to use the 0.8 kb active core of the −5SE to reduce SB cargo size. We confirmed that this core was sufficient to retain full regulatory activity, restoring wild-type Nanog activity at the SB launch site (Figure 5b). However, the added CBSs caused a nearly 2-fold reduction of enhancer activity as detected by *Nanog-mTurq* expression, irrespective of the orientation of the CBS-enhancer chimera within the launch site (Figure 5b). Similar effects were observed for CBSs positioned on either side of the enhancer. CBSs alone in the launch site did not significantly change the promoter-only baseline (Welch’s t-test, p = 0.07 and 0.13 for the two orientations; Figure 5b), which is consistent with an effect on the enhancer rather than the promoter.

**Figure 5.**
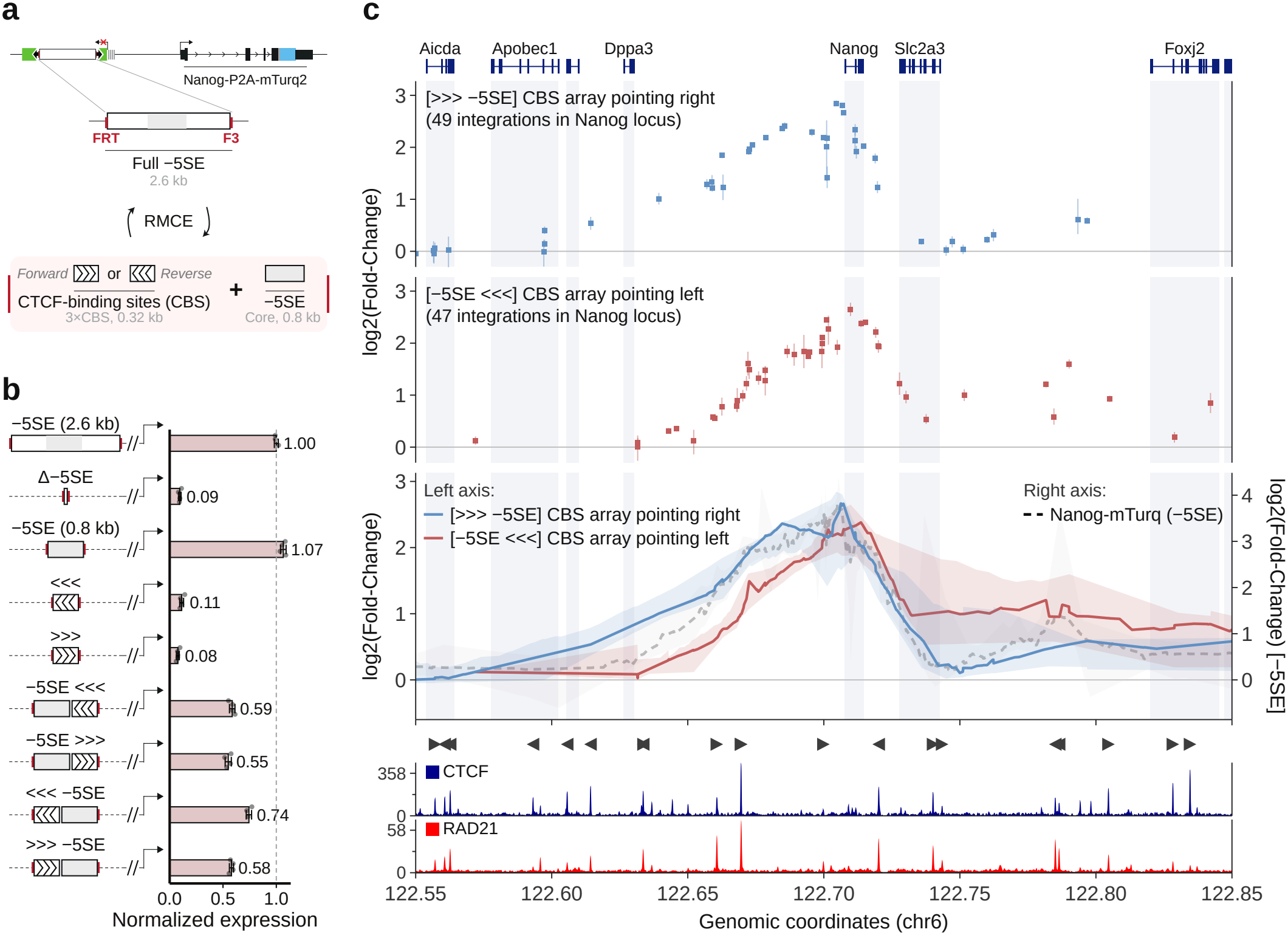
CBSs linked −5SE shift the realm-of-activation. (**a**) The *Nanog-P2A-mTurq2* gene with the RMCE cassette in the SB launch site 3.4 kb upstream of the TSS. The full 2.6-kb −5SE sequence is replaced with constructs that contain three tandem CTCF-binding sites (CBSs) in various configurations with the 0.8-kb active core of the −5SE sequence (indicated by gray shading). (**b**) Measured mTurq2 expression of cell lines carrying indicated constructs, normalized to the full 2.6-kb −5SE. Bars show mean ± SD of three to five independent clones; dots show the individual clones. CBSs alone did not significantly change the baseline of the inert insert (Welch’s t-test, p = 0.07 and 0.13). Chevrons indicate the three CTCF sites, pointing away from or towards the Nanog promoter, which is located to the right of the inserted constructs. (**c**) Effects of integrations of the “−5SE <<<“ construct (0.8-kb core followed by three CBSs that point towards this core) on Nanog-mTurq2 expression, plotted as in Figure 2a but separately for integrations in the −5SE <<< orientation (red) or the >>> −5SE orientation (blue) (47 and 49 integrations, respectively). Dashed line shows the −5SE trend of Figure 2a (note the separate y-axis on the right side).

Mobilization of the SB carrying the enhancer-facing CBS/ −5SE construct was relatively inefficient, yielding 96 integrations throughout the *Nanog* TAD. Although this limited the resolution, splitting the resulting activity maps by orientation of the integrations uncovered a remarkable trend (Figure 5c): the promoter-facing CBS array extended the effective reach of the −5SE by at least 50 kb relative to the opposite orientation, in which the CBSs separated the enhancer from the promoter. We propose that these oriented CBSs ‘catch’ cohesin-mediated loop extrusion events approaching from the promoter side. However, promoter-facing CBSs did not increase the absolute regulatory effect of the −5SE by itself, even at extended distances. Together, these results indicate that CBSs may introduce a trade-off between directional control over the enhancer’s regulatory reach and its overall potency.

### Variable responsiveness of other promoters

Next, we asked how −5SE relocation (without added CBSs) can influence other genes. To investigate this, we again mobilized the −5SE, but this time we isolated a set of clonal cell lines in which the −5SE hopped from the split-GFP launch site. We mapped the integration site for each clone and selected a subset for allele-specific mRNA sequencing.

Among these clones were five in which the −5SE was at or within 0.6 kb of its native position (the ancestral and parental lines and three re-integrations; referred to as near-WT), 16 clones with the −5SE at another position in the *Nanog* TAD (referred to as TAD clones), and 13 clones in which the −5SE had re-integrated at an ectopic site >1 Mb removed from the *Nanog* TAD or was lost from the genome entirely (collectively referred to as Δ−5SE; Figure S3). Allele-specific analysis indicated that *Nanog* mRNA from the *129/Sv* allele dropped on average 11.7-fold in the Δ−5SE group (Figure 6a). The *Nanog* mRNA levels from the *CAST/EiJ* allele increased on average 1.26-fold, suggesting a mild compensatory response due to a feedback loop *in trans*, presumably because levels of the two alleles combined showed a 1.36-fold decrease (Figure 6a). For subsequent analyses of the surrounding genes, we normalized the read counts from the *129/Sv* allele to the counts from the *CAST/EiJ* allele to correct for such possible trans-regulatory effects (see Methods). Using this approach, we determined that the −5SE in the near-WT position increases *Nanog* expression by 14.9-fold. Of the ten other expressed genes in the TAD, only *Slc2a3* showed a slight allele-specific decrease in the Δ−5SE group (1.15-fold lower, p_adj_ = 0.03) compared to the near-WT group (Figure 6b). Thus, −5SE acts as a highly selective activator of *Nanog* within the TAD.

**Figure 6.**
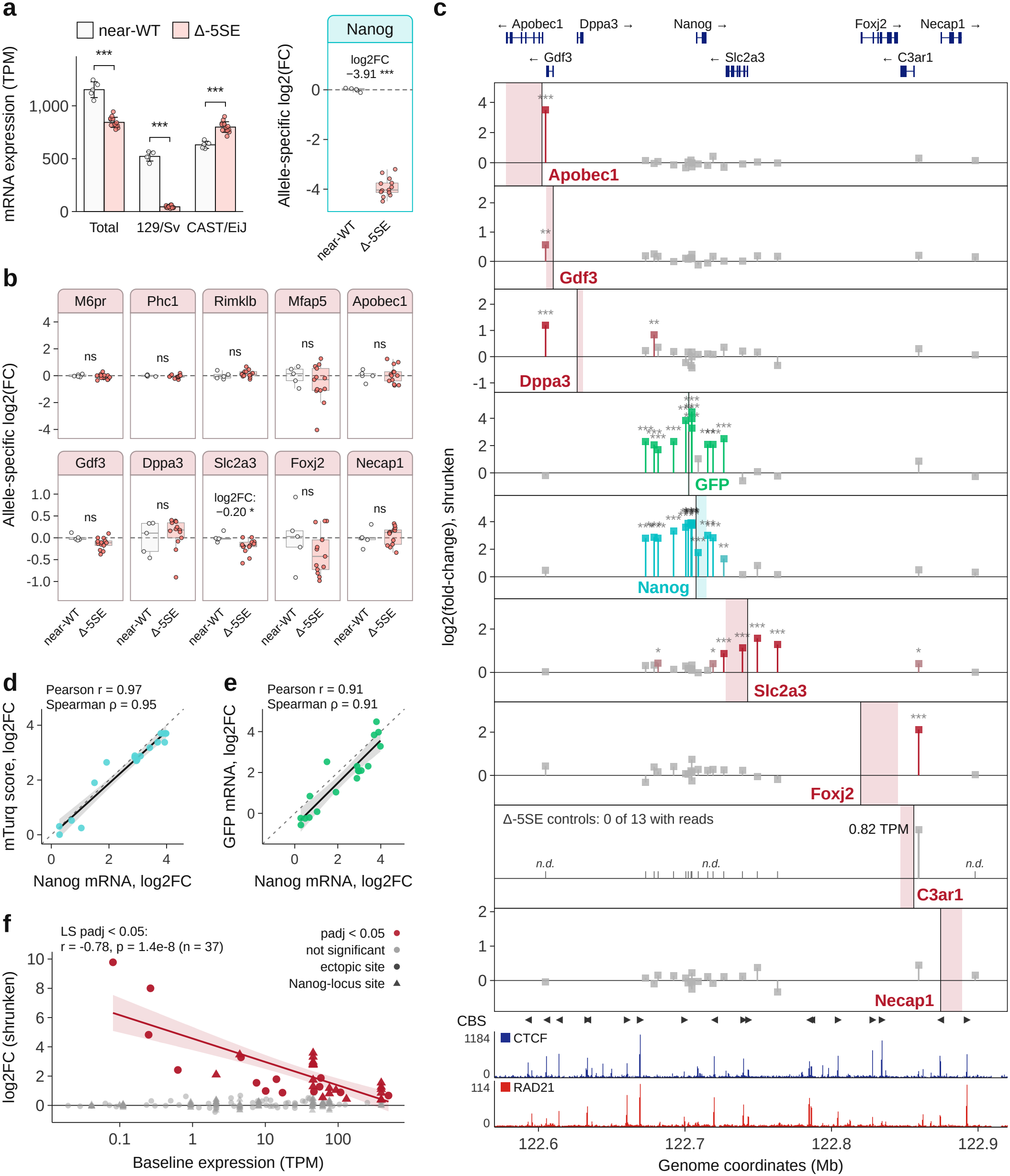
Variable responses to −5SE integrations of other promoters in the Nanog TAD. (**a**) Total and allele-specific *Nanog* expression levels according to mRNA-seq in near-WT clones (−5SE at or near its original position; n = 5) and Δ−5SE clones (−5SE removed from the locus; n = 13; Figure S3). Left panel: total and allele-specific Nanog mRNA (TPM). Allele-resolved values are total transcripts per million (TPM) multiplied by the fraction of SNP-informative reads from each allele. Bars show the mean ± SD; dots are individual clones (technical replicates averaged). Right panel: allele-specific fold-change for *Nanog* (Δ−5SE vs near-WT). Each clone is shown as the log_2_ ratio of 129/Sv to CAST/EiJ reads, relative to the mean of the near-WT group. Boxes show the median and interquartile range. The log_2_ fold-change and statistical significance were estimated with DESeq2 ^59^. (**b**) Allele-specific fold-change (as in a, right panel) for other protein-coding genes in the *Nanog* TAD. (**c**) Position-dependent effects of −5SE integrations on the expression of genes across the *Nanog* TAD. For each gene, expression is shown as the allele-specific log_2_ fold-change relative to the Δ−5SE group, with effect sizes estimated as shrunken log_2_ fold-changes using apeglm ^60^. Each lollipop represents the integration site and activation level in one clone. Significantly upregulated effects are colored and shaded by significance; gray, not significant. The shaded area marks the gene body; vertical line indicates the TSS. The GFP reporter did not have a *CAST/EiJ* counterpart, and was tested based on total read counts instead of allele-specific counts (using genome-wide size factors). *C3ar1* reads were detected in one clone, but not the control group, and is therefore shown as transcription per million (TPM) rather than fold-change; n.d., not detected. (**d-e**) Correlation of the Nanog mRNA activation level with the activation measured by fluorescence (d) or by GFP mRNA (e). Clones without corresponding sort-seq integrations within 1.5 kb of their site were not included. (**d**) Nanog-mTurq2 sort-seq (median log_2_ fold-change of the −5SE integrations within 1.5 kb of the clone’s integration site, either orientation) against the allele-specific Nanog log_2_ fold-change of the clone (n = 18: the five near-WT lines and 13 TAD clones; Pearson r = 0.97). (**e**) GFP mRNA (total-count log_2_ fold-change) against the allele-specific Nanog log_2_ fold-change, in the clones that carry the GFP reporter (n = 15: three near-WT clones and 12 TAD clones; Pearson r = 0.91). Solid line shows linear fit with 95% confidence interval. Dashed gray line marks x = y. (**f**) For 29 integration sites of the −5SE (consisting of the clones in the *Nanog* TAD and the ectopic clones; the near-WT set was excluded from this analysis; Figure S3), shrunken log_2_ fold-change of genes with a TSS within 250 kb of the integration site is shown against the baseline expression of the gene. Baseline expression is that of the −5SE-carrying allele in the Δ−5SE reference clones, in TPM. 227 site × gene pairs could be tested. Pairs with significant upregulation by the −5SE in their respective loci are shown in red (padj < 0.05, n = 37). Circles and triangles are sites outside and inside the *Nanog* TAD, respectively. Line shows linear fit through the significantly upregulated pairs only (Pearson’s r = −0.78) with a 95% confidence interval. Statistical significance for differential gene expression was determined by DESeq2 Wald tests on allele-specific counts (except GFP: total counts; Methods), with Benjamini-Hochberg adjustment. For Δ−5SE vs near-WT (a, b), the adjustment was across all genes within ±1 Mb of the native −5SE. For the re-integration clones (c, f), it was across all site × gene pairs within ±1 Mb of the insertion sites, pooled over sites. *p_adj_ < 0.05, **p_adj_ < 0.01, ***p_adj_ < 0.001.

Next, we examined clones with −5SE integrations at various positions across the *Nanog* TAD (Figure 6c; Figure S3). In these clones, effects on *Nanog* mRNA closely resembled the effects previously estimated by mTurq fluorescence at corresponding positions (Figure 6d), cross-validating the two approaches. Likewise, the mRNA measurements confirmed the strong similarity between the response landscapes of *Nanog* and *minCMV-GFP* (Figure 6e).

For six other genes in the *Nanog* TAD, at least one clone contained a −5SE insertion within 25 kb, a distance that we expected to permit activation if the promoter were compatible with −5SE activity. Strikingly, five of these six genes showed significantly (DESeq2 Wald test, adjusted p < 0.05) increased expression of the *cis* allele, although this ranged from 1.5 to 11.2-fold (Figure 6c). For example, *Slc2a3* activation was detected for four integrations that were located from 20 kb upstream to 15 kb downstream of its promoter, with the strongest effect (3.0-fold) observed at 7 kb upstream. Thus, the *Slc2a3* promoter can be activated by the *-*5SE, but it appears to be substantially less responsive than the *Nanog* promoter. We observed similar differences in responsiveness for other promoters. One integration 2.5 kb upstream of the *Apobec1* promoter and 5 kb downstream of the *Gdf3* promoter increased *Apobec1* expression 11.2-fold and Gdf3 expression 1.5-fold, while also boosting Dppa3 expression 2.3-fold from a distance of 22 kb. An integration located between *C3ar1* and *Necap1* led to weak activation of *C3ar1* expression, which was undetectable prior to enhancer insertion. The same integration increased *Foxj2* expression 4.3-fold from 39 kb away, while *Necap1* remained unaffected despite being only 15 kb away from the integration site. Together, these data show that the −5SE can act on most other genes in the *Nanog* TAD when placed in closer proximity to their promoters. This indicates that the selectivity of the −5SE for *Nanog* in its native position is mostly due to this location, which prevents functional interactions with other promoters. Furthermore, the wide range in activation levels of the other genes strongly suggest that promoters differ substantially in their responsiveness when the −5SE is inserted nearby.

### Variable activation of genes is inversely correlated with baseline activity

Although SB re-integrations are biased towards positions around the launch site, about half of the clonal cell lines carried −5SE integrations outside the *Nanog* TAD, often on different chromosomes. We performed mRNA-seq on 13 of such clones, focusing on integrations in locations that had particularly striking chromatin features (Figure S3a). In a few of these clones the −5SE could activate specific genes strongly (up to ∼900-fold) and over distances >150 kb (Figure S3b, c) – see below. Aggregation of the mRNA-seq data from all integrations inside and outside of the *Nanog* TAD revealed a striking inverse correlation between the fold-change in expression of significantly activated genes and their baseline expression levels (Figure 6f). This suggests that highly active promoters may function near saturation and may not be able to respond further to the nearby enhancer.

### −5SE can cause long-range erasure of H3K27me3 domains, associated with loops

In one clone the enhancer had integrated near a cluster of CBSs on chromosome 1 (Figure 7a). According to micro-C data ^41^ these sites form a strong chromatin loop with convergently oriented CBSs located almost 200 kb downstream. This loop encloses a repressive chromatin domain enriched for H3K9me2 and H3K27me3 and harbors two transcriptionally inactive protein-coding genes, *Rgs8* and *Rgs16*, at distances of 89 kb and 177 kb from the −5SE integration site, respectively. Remarkably, *Rgs16* was upregulated about 260-fold to 41 transcripts per million (TPM) after the enhancer was introduced, while *Rgs8* showed only minor induction (<1 TPM). This differential response mirrors their 3D interaction profiles: the *Rgs16* promoter resides at the loop anchor that frequently contacts the −5SE insertion site, whereas the *Rgs8* promoter lacks such structural proximity (Figure 7a). These data indicate that a pre-existing loop can be sufficient to allow for potent and selective activation of a gene by an ectopic enhancer over a distance >150 kb.

**Figure 7.**
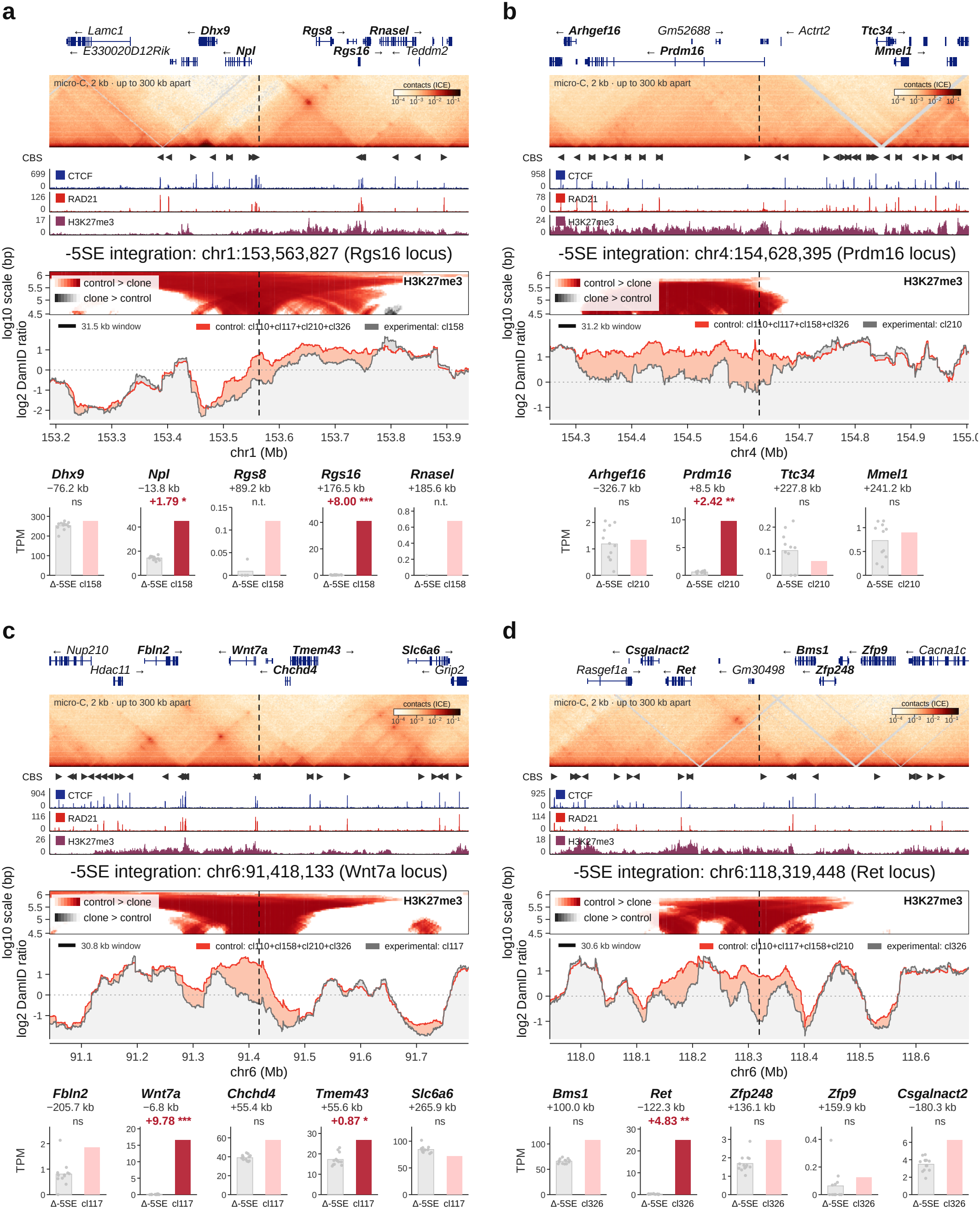
Partial erasure of H3K27me3 at selected −5SE integration sites. (**a-d**) Data are shown from four clones with a single −5SE integration in an H3K27me3-marked domain. Top panels show gene annotation track; ICE-balanced Micro-C contact map ^41^ and ChIP-seq tracks of CTCF, RAD21, and H3K27me3 in wild-type mESCs ^17,45,61^. Middle panels show allele-specific pA-DamID maps to visualize H3K27me3 depletion relative to four reference clonal lines in which the locus remained intact, comprising a near-WT clone and the other three clones with integrations far from the depicted locus. Bottom tracks show the log_2_ pA-DamID ratio (H3K27me3 over Dam-only; sliding window of 75 GATC fragments) in the reference clones (red line) and the clone with the integration (gray line); the dashed vertical line marks the integration site. Above it is a “domainogram” ^62,63^ marking significant changes in H3K27me3 at various window sizes (vertical axis). For each window size, regions with the largest 5% H3K27me3 decreases (red, control higher than the clone) or increases (grey) compared to the entire genome are highlighted. Bar charts at the bottom show allele-specific expression (TPM) of the genes in the integration region compared to the Δ−5SE reference, with the distance of each gene to the integration site, its apeglm-shrunken log_2_ fold-change and significance (ns, not significant; n.t., not tested). Statistical significance for differential gene expression was assessed using Benjamini-Hochberg adjustment across all integration site × gene pairs within ±1 Mb of the integration sites, pooled over sites (see Methods). *padj < 0.05, **padj < 0.01, ***padj < 0.001.

To investigate how the introduction of the −5SE in this locus affected the heterochromatic state, we performed allele-specific pA-DamID profiling of H3K9me2 and H3K27me3 ^31,64^. While H3K9me2 levels remained unchanged (Figure S5a), H3K27me3 was significantly reduced around the enhancer integration site and across the chromatin loop, particularly near the downstream loop anchor where *Rgs16* resides (Figure 7a). This pattern suggests that the −5SE primarily erases H3K27me3 at contact-enriched regions.

These results prompted us to analyze three additional clones with −5SE integrations near genes in H3K27me3 domains. In one of these, the enhancer had integrated into the first intron of *Prdm16*, approximately 9 kb from its silenced promoter (Figure 7b). This increased Prdm16 expression about 5-fold (a gene-level estimate that also includes reads from a distal alternative promoter), reaching ∼10 TPM. Allele-specific pA-DamID profiling of H3K27me3 revealed a marked decrease in this mark across the entire 360 kb gene body of *Prdm16*, but no pronounced changes upstream of the promoter or downstream of this gene. Possibly, transcriptional elongation following *Prdm16* promoter activation by −5SE is involved in the erasure of H3K27me3 from this gene. This is consistent with previous work indicating that transcription and associated H3K36 methylation can counteract H3K27me3 accumulation along gene bodies ^65-67^.

We observed a similar effect for a −5SE integration 6 kb upstream of *Wnt7a*, which is a virtually inactive gene embedded in a ∼200 kb H3K27me3 domain (Figure 7c). Here, the enhancer induced upregulation of Wnt7a by about 900-fold to 16 TPM, which was accompanied by a significant reduction in H3K27me3 signal across the *Wnt7a* gene body as well as upstream of this gene. *Wnt7a* resides within a 125 kb chromatin loop delimited by convergent CTCF sites directly upstream of its promoter and 76 kb downstream of its 3′ UTR. Although the enhancer itself was located just outside of this loop, we observed a decrease in H3K27me3 signal at the downstream loop anchor, but not in the middle of the loop or upstream of the distal anchor. This suggests that the looping brings the enhancer proximal to the distal anchor, facilitating local H3K27me3 erasure. Interestingly, another reduction in H3K27me3 was detected ∼300 kb downstream of the integration site, coinciding with a strong CTCF/RAD21-binding site oriented toward the enhancer. The region also contains two putative enhancers within the *Slc6a6* gene body, which may engage in enhancer-enhancer interactions with the −5SE; though this did not result in measurable changes to *Slc6a6* expression (Figure 7c). In this clone, we also mapped H3K9me2, and found that its signal was reduced in the same areas as H3K27me3 (Figure S5b).

Finally, a −5SE integration 126 kb upstream of the H3K27me3-embedded *Ret* gene led to a 28-fold increase in expression, to ∼25 TPM (Figure 7d). Micro-C data indicated that CBSs in the introns of *Ret* form a chromatin loop with convergent anchor sites 180 kb upstream of its promoter. While the −5SE was encapsulated within this loop, it was 55 kb from the distal loop anchor, thus lacking an apparent mechanism that could promote increased contact with *Ret*. pA-DamID profiling of this clone revealed a significant reduction of H3K27me3 levels that extended ∼60 kb from the enhancer integration site in both directions, including at the anchor site that interacts with *Ret*. H3K27me3 levels were also lower across the *Ret* gene body, consistent with the observed transcriptional activation. However, the area upstream of *Ret* showed increased H3K27me3 signal, suggesting that any communication between the −5SE and *Ret* promoter bypasses this intervening segment. We found reductions in H3K9me2 around both the enhancer site and *Ret*, but elevated signals in the intervening region (Figure S5c); this mirrors the pattern observed for H3K27me3 (Figure 7d). In addition, we found broader reductions for H3K9me2 in two areas 150 kb upstream of the integration site and downstream of *Ret*, although these changes did not correspond to detectable changes in transcription.

Together, these findings demonstrate that genes in H3K27me3 domains can be activated by the presence of a strong enhancer such as the −5SE, even when the enhancer is positioned at considerable distances. This activation is accompanied by erasure of long stretches of H3K27me3; in some cases this erasure may be mediated by long-range enhancer contacts, and in other cases it may be driven by transcription of the activated gene.

## DISCUSSION

### Improved hopping technology to map position dependencies

Here, we optimized a large-scale local transposon hopping approach ^8,17,30,68^ to relocate enhancers, and we used it to dissect the impact of genomic context on the ability of enhancers to activate multiple genes in a complex genomic locus.

### Main findings

The results provide several insights. First, the tested enhancers have the potential to activate promoters over tens of kilobases, but the efficacy varies with position in a manner that closely mirrors basal aspects of genome folding. Second, the two tested enhancers yielded near-identical landscapes, suggesting that their specific sequences play only a minor role in the establishment of the landscape. Third, CBSs near the enhancers can modulate enhancer reach, although to varying degrees. Fourth, promoters differ markedly in their responsiveness to a nearby enhancer; Fifth, the −5SE shows a marked ability to erase H3K27me3 over long distances.

### Each genomic locus may have a unique activation landscape

A previous study employed hopping of an enhancer throughout a “neutral” genomic region that lacked any native genes or regulatory elements ^8^. The resulting map showed that the ability of an enhancer to activate its target promoter declined monotonically with increasing distance both up- and downstream of the target gene, with effects detectable up to ∼100 kb on each side. Other recent studies that tested a much smaller number of enhancer – promoter distances in similarly “neutral” genomic regions also pointed to a decline of activity over a similar distance range ^9-11^. Our results in the *Nanog* TAD, which has a high density of genes and regulatory elements, show a more complex pattern: the decay of activity with distance differs up- and downstream of Nanog, and we observe a second “hill” of activity further downstream. A recent study in which a potent transcriptional activator was artificially tethered to various positions throughout a locus also suggested distinct landscapes ^69^. Thus, each genomic locus may have a different functional landscape, and each enhancer may have a realm-of-influence that is dictated by the local genomic context.

### Two different enhancers yield highly similar landscapes

We found that the −5SE and −45SE yield highly similar activation landscapes, except that the overall activity of −45SE is consistently lower than that of −5SE. This result contrasts somewhat with recent reports that a strong enhancer appeared to be able to reach farther than a weaker enhancer ^9-11^. This difference may be due to effects of the specific genomic region, or due to the different enhancers that were tested. A recent study that inserted enhancers throughout the genome likewise found that genomic context shapes target selection more than enhancer identity ^12^.

### Combined default and cohesin-driven 3D folding explain landscape

The activation landscape that we mapped strongly correlates with the 3D contacts of the *Nanog* promoter as governed by the default distance decay function in combination with cohesin-driven modulation of genome folding. However, contacts of the *Nanog* promoter with H3K27ac-marked elements (which are known or putative enhancers themselves) do not correlate with our functional map. One possible interpretation of this paradoxical finding is that these pre-existing contacts somehow do not facilitate promoter activation by the inserted enhancer, for example because the (putative) enhancers involved in these promoter contacts compete with the inserted enhancer for functional interactions. An alternative explanation is that RCMC, which relies on chromatin digestion by micrococcal nuclease, suffers from a bias towards H3K27ac-marked sequences, which are more accessible. Based on our results, we suggest that such contacts involving H3K27ac-marked sequences should be interpreted with caution.

### Role of CBSs

Individual endogenous CBSs may contribute only marginally to the regulatory landscape of the *Nanog* TAD, because we observe only subtle transitions in enhancer activity near a few of the endogenous CBSs. It is more likely that the *collective* action of multiple CBSs throughout the region modulates enhancer – promoter interactions. By linking strong CBSs to the −5SE we find that CBSs have the potential to increase the reach of an enhancer by tens of kilobases in one orientation, although this is accompanied by a reduced overall activity of the enhancer. The striking example of the −5SE integration just downstream of a cluster of CBSs in the Npl-Rgs16 region (Figure 7a) strongly suggests that an optimally positioned combination of CBSs and an enhancer can have profound impact on gene activity over long distances.

### Possible insulating effect of Slc2a3

Particularly intriguing is the relatively steep decay of enhancer activity downstream of *Nanog*, declining to zero activity near *Slc2a3*, followed by a “hill” of activity further downstream (Figure 2a). This suggests that *Slc2a3*, or a nearby unknown element, can act as an insulator. *Slc2a3* itself can be activated by the −5SE from nearby positions both upstream and downstream of this gene where the enhancer fails to activate Nanog (Figure 6c). Possibly, at these positions the *Slc2a3* promoter efficiently competes with the *Nanog* promoter for activation by −5SE. Many other studies have pointed to competition between promoters ^12,17,27,28,70-73^, but the underlying mechanisms are still poorly understood.

### Transcribed regions may suppress enhancer activity

We found that enhancer integrations within transcribed genes appear less active than flanking integrations. We also noticed an immediate drop in *Nanog* activation when the enhancer was inserted into its own gene body (Figure 2a). Although in isolation, this may be explained by effects on RNA processing or transcript stability, we observed that integrations in the *Nanog* gene also cause a drop in activity of the GFP reporter gene (Figure 3e and 6c), which cannot be reconciled by a change in transcript stability. It is possible that the *minCMV* promoter is outcompeted by the *Nanog* promoter in these positions. An interesting possibility is that transcription through the integration site may suppress the enhancer. This is in line with earlier observations in *Drosophila* ^74,75^ and may be related to the suppression of cryptic promoter activity inside transcription units by H3K36me3 ^76^.

### Saturation of promoter response

The correlation between enhancer activation and estimated contact frequency with the *Nanog* promoter (after removal of H3K27ac contacts) is strong, but not linear (Figure 4d). The curve is suggestive of saturation of *Nanog* promoter activity at high contact frequencies. A similar saturation was previously reported for the Sox2 enhancer – promoter pair ^8^. Our analysis of all tested promoters combined (Figure 6f) further indicates that there may be an upper limit to the activation, possibly dictated by the precise promoter sequence. The *minCMV-GFP* reporter showed less saturation than the *Nanog* promoter, as indicated by the sharper peak in the landscape around this promoter. Indeed, its baseline activity according to mRNA-seq is 10.9-fold lower than that of *Nanog*.

### Differences in promoter responsiveness

We observed a wide range of responses of promoters to the nearby integrated −5SE, from undetectable activation to >100-fold (Figure 6f). Absolute transcriptional gains detected by mRNA-seq ranged from as low as 0.8 TPM for the silent *C3ar1* gene (at only 3 kb distance), to about 800 TPM for the already highly active *Slc2a3*. Notably, *C3ar1* is highly active in some other cell types ^77^, indicating that −5SE is unable to drive full activity of this promoter by itself; possibly a lineage-specific promoter-binding factor or support from another (cell-type specific) enhancer is required to enable activation of the *C3ar1* promoter to physiological levels. This contrasts with some promoters in the H3K27me3 domains, such as *Rgs16* and *Wnt7a*, which are essentially silent but activatable by the −5SE. These examples illustrate that the state of promoters – be it their basal activity, chromatin composition or the proteins that they bind – may dictate the responsiveness to enhancers. Differences in enhancer – promoter compatibility ^23,24,26,78^ may additionally play a role. Other recent studies also point to differential responses of promoters to enhancers in genomic contexts ^11,79^.

### Remodeling of H3K27me3

In four clones with integrations outside the *Nanog* TAD, genes embedded in H3K27me3 heterochromatin were activated from distances up to 176 kb from the integrated enhancer. The repressive chromatin mark H3K27me3 was partially erased across tens to hundreds of kb. A few papers have reported related observations. In one report, the enhancer-binding proteins CDX2 and GATA1 were shown to counteract long-range spreading of H3K27me3 domains at many genomic locations ^80^. However, in that study the responsible enhancers were not pinpointed. In an earlier study, deletion of the distal α-globin enhancer caused H3K27me3 accumulation along the hemoglobin α2 gene, concomitant with loss of transcription of this gene ^81^. This may be similar to the effect that we observed at the *Prdm16* gene, where a −5SE insertion caused activation of the gene and reduction of H3K27me3 levels exactly along the length of the gene. Most likely, the activated transcription itself or the associated H3K36me3 mark ^65-67^ leads to erasure of H3K27me3. However, in other clones we found that the inserted enhancer can cause long-range erasure of H3K27me3 far beyond individual transcription units, suggesting that there may be a second mechanism that is independent of transcription or H3K36 methylation. Our hopping technology and the resulting observations are an excellent starting point to further study the underlying mechanisms that determine the reach and strength of enhancer effects on gene activity and chromatin composition.

## ACKNOWLEDGMENTS

We thank members of our lab and division for their valuable feedback and helpful discussions. We are especially grateful to Christine Moene, Mathias Eder and Lise Dauban, who shared their time, expertise and protocols; and Lise Dauban for designing the split-GFP construct. We thank the NKI Genomics, Flow Cytometry and Research High Performance Computing core facilities for technical support. This work was supported by the European Research Council (ERC Advanced Grant RE_LOCATE, 101054449, to B.v.S.), funded by the European Union. Views and opinions expressed are however those of the authors only and do not necessarily reflect those of the European Union or the European Research Council. Neither the European Union nor the granting authority can be held responsible for them. Research at the Netherlands Cancer Institute is supported by an institutional grant of the Dutch Cancer Society and of the Dutch Ministry of Health, Welfare and Sport. The Oncode Institute is partially funded by the Dutch Cancer Society.

## AUTHOR CONTRIBUTIONS

M.V. and B.v.S. conceived and designed the project. M.V. designed and performed all wet-lab experiments, wrote scripts, performed data analyses, and prepared all figures. V.F.S. processed RNA-seq and pA-DamID data. M.V. and B.v.S. wrote the manuscript.

## DECLARATION OF GENERATIVE AI AND AI-ASSISTED TECHNOLOGIES IN THE MANUSCRIPT PREPARATION PROCESS

During the preparation of this work the authors used Claude (Anthropic) to build an interactive tool for exploring the data and composing the figure panels from the authors’ analysis output, to restructure and document the analysis code for public release, and to edit the wording of parts of the manuscript. The underlying analyses were designed and first implemented by the authors; no data were generated or altered by the tool. The authors reviewed and verified the code and figures against the original analyses, and take full responsibility for the content of the published article.

## SUPPLEMENTAL INFORMATION

Figures S1–S5 follow the Methods.

## METHODS

### EXPERIMENTAL

#### Cell culture

Experiments were performed using a F121/9 (CAST/EiJ × S129/Sv) female F1 hybrid mouse embryonic stem cell (mESC) line carrying an endogenously expressed Cas9 gene with a destabilization domain (ddCas9) at the Rosa26 locus ^31^.

Derived clonal lines were maintained in 2i + LIF (leukemia inhibitory factor) conditions. In brief, cells were grown on 0.1% gelatin-coated plates in a 1:1 mixture of serum-free DMEM/F12 and Neurobasal medium (Gibco), supplemented with N-2 and B-27 supplements (Gibco), 0.05% BSA (Gibco), LIF at 1 × 10^4^ U/mL (Millipore), 1 μM MEK inhibitor PD0325901 (mirdametinib, MedChemExpress), 3 μM GSK-3β inhibitor CHIR99021 (laduviglusib, MedChemExpress), 0.15 mM 1-thioglycerol (Sigma-Aldrich), and 1% penicillin–streptomycin (Gibco, 15070063). Cells were passaged every 2 days using ESGRO Complete Accutase (Millipore) for enzymatic dissociation. For transfections, cells were split the day before and again on the day of transfection to facilitate reverse transfection. Cells were routinely tested to rule out Mycoplasma contamination.

#### Genome engineering of SB launch site in Nanog locus

We cloned the pMV005 plasmid, which contains a hygromycin-thymidine kinase (HyTK) selection cassette under the mouse PGK promoter (mPGK), flanked by FRT/F3 recombination sites, and embedded within Sleeping Beauty (SB) inverted terminal repeats (ITRs) for transposase-mediated mobilization (Table S1). The SB interrupts the coding sequence of an eGFP gene under a minimal CMV promoter with six upstream tetO repeats for tetracycline-inducible expression. We linearized the pMV005 plasmid with NheI-HF (NEB) and NotI-HF (NEB) in 1x CutSmart buffer at 37°C, and purified the resulting 4.6 kb fragment with the Isolate II PCR and Gel kit (Bioline).

To delete the −5SE enhancer on the S129/Sv allele and replace it with a split-GFP SB launch site, we transfected 6 × 10^5^ cells with 7.5 µL Lipofectamine 2000 (Invitrogen, 11668019), 1 µg cut pMV005 plasmid, and 0.75 µg of gRNA007 and gRNA008 plasmids, which target the 5′ and 3′ ends of the −5SE as previously described ^33^ (Table S1). The linear fragment was transfected without homology arms, relying on CRISPR-induced double-strand breaks to facilitate insertion. We added 500 nM Shield-1 (AOB1848, Aeobius) to the medium to stabilize the endogenously expressed ddCas9 protein. Two days after transfection, cells were put under hygromycin selection (200 μg/mL, 10687010, Invitrogen) to select HyTK-expressing cells. One week after starting selection, 64 colonies were expanded and screened. We validated the removal of the endogenous −5SE and insertion of pMV005 on the S129/Sv allele with PCR and Sanger sequencing (primers in Table S1). We recovered a clone with the correct genotype (pMV005 fragment inserted in mm10 chr6:122701599-122704154).

#### Recombination-mediated cassette exchange

We used recombinase-mediated cassette exchange (RMCE) to swap the HyTK cassette in the genomic SB launch site with the deleted −5SE sequence. We transfected 6 × 10^5^ cells with 7.5 µL Lipofectamine 2000, 0.5 µg Flp recombinase expression plasmid (Addgene #13787), and 1-2 µg pMV001, which contained the deleted −5SE sequence (mm10, chr6:122701596-122704171) flanked by FRT/F3 repeats (Table S1). Three days after transfection, 2.5 µg/mL ganciclovir was added to the medium to select against cells that retained the HyTK cassette. One week after selection, colonies were picked and expanded, followed by gDNA extraction and PCR screening for the −5SE insert. For the experiments in Figures 3a and 5b, we replaced the HyTK cassette with other inserts in the same way (Table S1): the −5SE and its 0.8-kb core, a partial −45SE, three tandem CTCF binding sites (3×CBS) in either orientation, the core combined with 3×CBS, and a 50-bp inert sequence (plasmid pME037 ^17^). The orientation of the CTCF sites is relative to the Nanog promoter when located in the launch site (‘>>>‘ towards it, ‘<<<‘ away from it).

#### Tagging the Nanog gene with fluorescent markers

We designed allele-specific gRNAs targeting the stop codon of Nanog (Table S1) using the Benchling CRISPR tool (https://www.benchling.com). To attach fluorescent tags to the Nanog gene, we cloned two plasmids as homology-directed repair (HDR) templates: pMV015 (mTurq2; S129/Sv allele) and pMV016 (mCherry; CAST/EiJ allele). We used allele-specific primers to PCR amplify ∼1 kb homology arms from F1 hybrid (CAST/EiJ × S129/Sv) genomic DNA, and incorporated a P2A sequence upstream of the fluorescent tag in-frame with the Nanog coding sequence to enable co-expression (Table S1).

We transfected 6 × 10^5^ cells with 7.5 µL Lipofectamine 2000, 0.75 µg pMV015, 0.75 µg pMV016, 0.5 µg gRNA020, and 0.5 µg gRNA022. Following transfection, we added 1 µL DNA-PKcs inhibitor M3814 (MedChemExpress, HY-101570; 1 mM stock, for 24 h) to block non-homologous end joining. Successful HDR resulted in co-expression of Nanog and both fluorescent markers. We isolated double-positive (mTurq^+^/mCherry^+^) cells by fluorescence-activated cell sorting (FACS) on the BD FACSAria™ Fusion Flow Cytometer, using a 442 nm V[F] laser with 470/20 nm filter for mTurq2, and a 561 nm YG[D] laser with 610/20 nm filter for mCherry. Sorted cells were expanded into clonal lines, and the knock-ins were validated by PCR and Sanger sequencing, using SNPs to verify each fluorescent tag was inserted on the correct allele.

All cell lines descend from the F121/9 ddCas9 line (WT); the lines used for the hopping screens and for the FACS measurements, and the construct that each carries, are listed in Table S1. The same table gives the sequences of all gRNAs and primers and the size and main features of each plasmid; the plasmid maps (SnapGene files) are provided as Supplementary Files.

#### Flow cytometry measurements

To compare the effect of different inserts on Nanog-P2A-mTurq2 expression in the SB launch site (Figure 3a, Figure 5b), we measured cells on an analytical flow cytometer (BD LSRFortessa), using a 405 nm V[F] laser with a 470/20 nm filter for mTurq2. Inserts were measured in up to five independent flip-in clones (separately isolated colonies after RMCE; clones per construct in Table S4). Fold-changes in mTurq2 intensity were calculated after subtracting autofluorescence, estimated from lines without detectable mTurq2, and after placing measurements from different days on a common scale using samples shared between days (Table S4). They were normalized to the line carrying the 50-bp inert insert (Figure 3a) or to the parental line carrying the −5SE at its endogenous position (Figure 5b). CBS-only lines were compared with the inert insert by Welch’s t-test on the clone-level values. Bars show the mean ± SD between clones, or between repeat measurements for a line with a single clone. Because 405 nm excitation yields more autofluorescence than the 442 nm V[F] laser of the BD FACSAria Fusion used in sorting experiments, this background makes up a larger fraction of the measured signal, and any background remaining after subtraction compresses the ratio between conditions. Fold-changes obtained on the analytical cytometer were therefore systematically underestimated: the same comparisons measured on the sorter gave slightly larger fold-changes, which were also more consistent with the RNA-seq data. The reported values should be read as a lower bound, and are comparable within, but not between, instruments.

#### SB mobilization and FACS-based selection of hopping events

We induced SB hopping by transfecting cells with pME07 ^17^, which provides bicistronic expression of the SB100x transposase ^82^ and the human nerve growth factor receptor (LNGFR) under the human PGK promoter. We used approximately 5 µg of plasmid and 15 µL Lipofectamine 2000 per million cells. For the experiments in Figures 2, 3 and 5, we enriched for cells expressing SB transposase using MACS MS columns (130-042-201, Miltenyi Biotec) and LNGFR MicroBeads (130-091-330, Miltenyi Biotec) 30 h after pME07 transfection, according to manufacturer’s instructions. Five days after induction of SB hopping, we transfected the cells with pCAG-tTA2 (Addgene #104102) to transiently activate the split-GFP reporter (5 µg of plasmid and 15 µL Lipofectamine 2000 per million cells). Two days after this second transfection, GFP-expressing cells were sorted by FACS using a 488 nm BL[B] laser and 530/30 nm filter (gating strategy shown in Figure S4a).

#### Expression level-based sorting of hopping pools (sort-seq)

For the experiments in Figures 2, 3 and 5, cells expressing the split-GFP hopping reporter were sorted into pools in 6-well format. We expanded the hopping pools over the course of one week in the presence of doxycyclin (2 µg/mL; D9891-1G, Sigma Aldrich) to suppress further tTA activity; doxycycline was still present in the medium at the time of sorting. Following this expansion, cells were sorted by FACS into eight bins based on mTurq2 signal, spanning the full range of Nanog-P2A-mTurq2 expression observed in the hopping pool. The gating strategy is shown in Figure S4b (mTurq2) and S4c (GFP). In brief, cells were first gated on a defined range of mCherry fluorescence (co-expressed with Nanog from the unmodified CAST allele; the same tolerant gate for every pool, with more than 95% of the cells inside) to exclude outlier cells with potential trans-regulatory alterations. Subsequently, we applied eight slanted gates (P1-P8) to the mTurq2 signal, offset relative to forward scatter to account for cell size-dependent variation in fluorescence intensity. Sorting hopping pools for GFP signal, we only used six gates (P1-P6) to cover the narrower dynamic range of expression. Sorting was performed using a 4-way sort configuration on a BD FACSAria Fusion Flow Cytometer, enabling simultaneous isolation of four bins. For each hopping pool, we collected 1-4 × 10^5^ cells per gate. We extracted gDNA from the sorted populations using the ISOLATE II Genomic DNA Kit (BIO-52067, Bioline). DNA concentration was determined using a Qubit 4 fluorometer (Invitrogen).

We performed sort-seq on three hopping screens in the Nanog-P2A-mTurq2 line that differ in the element carried by the SB: the −5SE (Figures 2, 3 and 5; three pools), the −45SE (Figure 3; three pools) and the 0.8-kb core of the −5SE followed by three CTCF binding sites (Figure 5c; one pool), named HP2396, HP2715 and HP2712 in Table S3. One replicate cell pool of the −5SE hopping screen was also sorted on GFP, which reports the minCMV promoter of the reconstituted reporter (Figure 3d-f). Doxycycline was added to the culture medium for >48 h leading up to the hopping screen sorts, so that residual pCAG-tTA2 could not drive GFP or *Nanog-mTurq* through the TRE.

#### Cell culture for hopped SB clones and pools

For the experiments in Figures 6 and 7 and Figure S3, cells expressing the split-GFP hopping reporter were sorted as single cells in cone-bottom 96-well plates by FACS and expanded into colonies for 7-10 days. Once sufficiently grown, we split the colonies and seeded the cells onto 0.1% gelatin-coated flat-bottom 96-well plates for further expansion as clonal cell lines. We obtained crude lysates from clonal lines by lysing approximately 5 × 10^4^ cells with 60 µL DirectPCR Lysis Reagent (102-T, Viagen Biotec) supplemented with 100 µg/mL proteinase K, according to manufacturer’s protocol. Reintegrations were mapped using Tn5-tagmentation (see below).

#### Mapping SB integration sites with Tn5-tagmentation

SB integration sites were mapped using a Tn5 tagmentation-based approach to amplify genomic regions adjacent to the transposon ITRs ^44^. The experimental workflow and library preparation were adapted from a previously described protocol ^83^, with modifications as detailed below.

For SB mapping in clonal cell lines (Figures 6 and 7 and Figure S3), we used tagmentation reactions containing 3 µL crude lysate, 1 µL Tn5 transposome (0.2 µg/µL), and 10 µL 2x TD buffer (20 mM Tris(hydroxymethyl)-aminomethane; 10mM MgCl_2_; 20% (v/v) dimethylformamide; pH 7.6) in a final volume of 20 µL. Reactions were carried out at 55°C for 10 minutes, after which Tn5 activity was quenched by adding 4 µL 0.2% (v/v) SDS. To increase SB transposon template in the tagmented DNA, we performed linear amplification on the 5’ SB ITR using 10 μL of tagmented DNA, 1.25 μL LD027 primer (1 μM; Table S1), 2.5 μL dNTPs (10 mM), 5 μL 5x Phusion HF Buffer (NEB), and 0.25 μL Phusion HS Flex polymerase (2 U/ μL; NEB) in a final volume of 25 μL. Linear amplification was carried out under the following conditions: 1 min at 98°C, followed by 45 cycles of 10 s at 98°C, 20 s at 62°C and 1 min at 72°C. The enriched SB fragments were subsequently amplified in PCR1, using 5 μL of the enrichment amplicons, 1.25 μL MEP34 primer (10 μM; Table S1), 1.25 μL i5 (N5xx) index primer (10 μM; Nextera Index Kit, Illumina), 2.5 μL dNTPs, 5 μL 5x Phusion HF Buffer, and 0.25 μL Phusion HS Flex polymerase in a final volume of 25 μL. PCR1 was carried out in the following conditions: 1 min at 98°C; 5 cycles of 10 s at 98°C, 20 s at 62°C and 1 min at 72°C; followed by 10 cycles of 10 s at 98°C and 1:20 min at 72°C; with a final extension step of 5 min at 72°C. The library preparation was continued in PCR2, using 2 μL of PCR1 amplicons, 1 μL MEP142 primer (10 μM; Table S1), 1 μL i7 (N7xx) index primer (10 μM; Nextera Index Kit, Illumina), 2 μL dNTPs, 4 μL 5x Phusion HF Buffer, and 0.25 μL Phusion polymerase (Promega) in a final volume of 22 μL. PCR2 was carried out under the following conditions: 1 min at 98°C; 12 cycles of 10 s at 98°C, 20 s at 63°C and 1 min at 72°C; with a final extension step of 2 min at 72°C.

For SB mapping in hopping pools (Figures 2, 3 and 5), tagmentation reactions were carried out for each sorted bin (P1-P8) in 100 µL volumes, consisting of 50 µL 2x TD buffer, 38 µL gDNA input, and a variable amount of Tn5 transposome adjusted to gDNA input (1 µL transposome per 100 ng gDNA). Tagmentation reactions were carried out as described above. The tagmented gDNA was purified using AMPure XP beads (Beckman Coulter) in 1:1.8 ratio (sample:beads) according to manufacturer’s instructions, and diluted to a concentration of 10 ng/µL. We performed linear amplification of the SB ITRs using 50 ng tagmented gDNA, 12.5 µL Q5® Hot Start High-Fidelity 2X Master Mix (NEB), 1.25 µL LD027 (1 µM), and 1.25 µL MEP9 (1 µM; Table S1), in a final volume of 25 µL. The linear amplification was carried out as follows: 1 min at 98°C, followed by 50 cycles of 12 s at 98°C, 20 s at 62°C and 1:20 min at 72°C.

Two parallel PCR1 reactions were set up to amplify either the SB-genomic DNA junction of the 5’ SB ITR or the 3’ SB ITR. The PCR1 reactions contained 5 μL of the enrichment amplicons, 1.25 μL MEP34 or MEP11 primer (10 μM; Table S1), 1.25 μL i5 (N5xx) index primer (10 μM; Nextera Index Kit, Illumina), and 12.5 µL Q5® Hot Start High-Fidelity 2X Master Mix, in a final volume of 25 μL. PCR1 was carried out in the following conditions: 1 min at 98°C; 5 cycles of 10 s at 98°C, 20 s at 64-65°C and 1 min at 72°C; followed by 10 cycles of 10 s at 98°C, and 1:20 min at 72°C; with a final extension step of 5 min at 72°C. For PCR2, we used 2 μL PCR1 amplicons, 1 μL MEP142 primer (10 μM), 1 μL i7 (N7xx) index primer (10 µM), and 10 µL NEBNext® High-Fidelity 2X PCR Master Mix (NEB), in a final volume of 22 µL. PCR2 was carried out as follows: 1 min at 98°C; 12 cycles of 12 s at 98°C, 20 s at 65°C and 1 min at 72°C; with a final extension step of 2 min at 72°C. For each sorted bin from the hopping pool (P1-P8), we performed 6-12 of these library preparation reactions (linear amplification, PCR1, and PCR2) in parallel with unique indices.

Following PCR2, amplicons carrying unique sequencing indices were pooled to generate sequencing libraries. Libraries were sequenced using 150-bp paired-end reads on a NextSeq 550 platform (Illumina). A 10% PhiX spike-in was included to increase sequence diversity and improve base-calling accuracy.

#### RNA-seq

After mapping the SB re-integration sites in clonal cell lines, we expanded clones of interest in medium without doxycycline and performed transcriptome profiling by poly(A)-based RNA sequencing. Approximately 24 h after seeding, cells were washed once with ice-cold PBS, after which we harvested one million cells per sample. The cells were subsequently suspended in 600 µL RLT buffer (RNeasy Mini Kit, 74104, Qiagen) and stored at −70 °C until RNA isolation. RNA was isolated using the RNeasy Mini Kit. Libraries were prepared using the TruSeq Stranded mRNA Library Prep kit (20020594, Illumina) with TruSeq RNA Single Index Set A (Illumina). Libraries were sequenced as paired-end 51-bp reads on a NovaSeq platform, generating approximately 20-25 million reads per condition. We sequenced 40 libraries from 37 clonal lines in two runs, after excluding one line that proved not to be clonal; three lines were sequenced in both runs as technical replicates. Between 13 and 25 million reads per library were assigned to genes, and between 2.4 and 5.0 million to one of the two alleles (Table S2).

#### pA-DamID

We performed pA-DamID on H3K27me3 histone modifications as previously described ^31,84^, in two replicates per clone and modification, in five clonal lines (Table S2). For some clones, we also performed pA-DamID on H3K9me2 and H3K9me3 histone modifications. We collected 1 × 10^6^ cells by centrifugation (500 × g, 3 min) and washed them sequentially with PBS and digitonin wash buffer (DigWash; 20 mM HEPES–KOH pH 7.5, 150 mM NaCl, 0.5 mM spermidine, 0.02% digitonin, and cOmplete protease inhibitor cocktail). We incubated cells in 200 µl DigWash containing primary antibodies (1:100 dilution; H3K9me3 (Diagenode, C15410193), H3K9me2 (Active Motif, 39239), or H3K27me3 (Millipore, 07-449)) for 2 h at 4°C with rotation, followed by a wash step with DigWash. We then incubated samples with pA-Dam (1:200; 60 U; NEB) for 1 h at 4°C and performed two additional washes. Finally, we induced Dam methyltransferase activity by incubating cells in 100 µl DigWash supplemented with 80 µM S-adenosylmethionine (SAM) for 30 min at 37°C. For each cell line, we also processed a control sample of 1 × 10^6^ cells without antibody incubation to normalize for chromatin accessibility and amplification bias, where we added 4 U Dam enzyme (NEB, M0222L) during the activation step.

After the activation step, we pelleted the cells and extracted genomic DNA (Bioline, BIO-52067). We digested 500 ng genomic DNA with DpnI (10 U; NEB) at 37°C in 1x CutSmart buffer in a total volume of 10 µl for 8 h, followed by heat inactivation at 80°C for 20 min. We performed poly(A) tailing by adding 5 µl of a reaction mix containing 1x CutSmart buffer, Klenow fragment (NEB), and dATP, and incubated samples at 37°C for 30 min followed by 20 min at 75°C.

We ligated adaptors by adding 15 µl ligation mix (1x T4 ligase buffer (NEB), 1 µL T4 DNA ligase (Roche), x-Gen stubby adaptor (IDT)) and incubated reactions for ∼16 h at 16°C, followed by 10 min at 65°C. We amplified libraries by PCR using 4 µl ligated DNA, x-Gen dual combinatorial indices (IDT; 125 nM final concentration), and MyTaq RedMix (Bioline) in a total volume of 40 µl. We used the following cycling conditions: 94°C for 1 min; 14 cycles of 94°C for 30 s, 58°C for 30 s, and 72°C for 30 s; and a final extension at 72°C for 2 min. We prepared amplified libraries for high-throughput sequencing and sequenced them as 100-bp single-end reads on a NovaSeq platform, generating approximately 25 million reads per sample.

### COMPUTATIONAL ANALYSES

#### Tagmentation mapping

We processed the SB-genome junction reads with the pipeline that we used previously to map SB integrations ^17,31^, which builds on tagmentation-based mapping of mobile DNA ^44^. Reads were aligned to the mm10 mouse reference genome (release M23) ^85^, and an integration required a median mapping quality ≥10. For the pools with the launch site at the position of the −5SE, the reference carried the launch-site cassette and the *Nanog* tag in silico, and the positions were converted back to mm10. For the sort-seq samples, the position of an integration was called jointly across all sorted bins, and unique Tn5 ends were counted. Counts were only considered when the integration was called by at least 2 unique Tn5 ends in the same tagmentation reaction.

#### Sort-seq

The fluorescence score of an integration was the sum of the bin mean fluorescent intensity (MFI) weighted by its read share in each sorted bin (reads normalized to the bin total and to the fraction of sorted cells in the bin), averaged over the libraries prepared from the 5’ and the 3’ inverted terminal repeats (ITRs) of the SB transposon. We left out integrations at the SB launch site (cells with the SB still at its pre-launch (home) location cannot restore GFP, and calls next to it are frequently mismapped due to the homology with the mTurq marker), and in the 5’ UTR and exons of *Nanog* when measuring the mTurq marker, as these disrupt the reading frame of the marker and misreport transcriptional activity.

The response of an integration was defined as the log_2_ fold-change of its normalized MFI over the median score of the integrations mapping outside the *Nanog* TAD and the surrounding TADs (none within 1 Mb of the *Nanog* gene) in the same pool, with a confidence interval given by the 2.5-97.5% quantile range of 1,000 Poisson bootstrap replicates. Autofluorescence was subtracted from the scores and from the baseline before taking the ratio (measured in lines without the marker; for the minCMV-GFP screen, see ‘Calibration of the background correction for the minCMV-GFP screen’).

In formal terms, let *n*_*i,b*_ be the number of unique Tn5 ends of integration *i* in sorted bin *b, N*_*b*_ the number of unique Tn5 ends of all integrations in that bin, *c*_*b*_ the fraction of the sorted hopping pool that was collected in that bin, and *F*_*b*_ the MFI of that bin. The weight of the integration in the bin is then

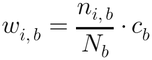

and its fluorescence score is the weighted mean of the bin fluorescence over the *B* sorted bins (*B* = 8 for the mTurq2 sorts and *B* = 6 for the GFP sort):

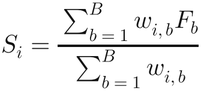

*S*_*i*_ was calculated separately for the 5’ and the 3’ SB ITR library and the two values were averaged. The response of the integration is then

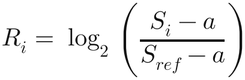

in which *a* is the autofluorescence and *S*_ref_ the median score of the integrations that map outside the *Nanog* TAD and the surrounding TADs in the same pool.

Profiles along the locus were summarized without binning: 1,000 random subsets of the integrations of a hopping screen were each linearly interpolated onto a common grid (with a 10-bp gap between grid point), and the median interpolation is plotted with a band covering the 2.5-97.5% quantile range of the subsets. Subsets comprised 5√n integrations for the pooled profiles.

Integrations of the −5SE in the *Nanog-P2A-mTurq2* reporter line (pools 1-3) were plotted at their mapped position within chr6:122.55-122.85 Mb (mm10), colored by strand (Figure 2a). Throughout, ‘*Nanog* TAD’ refers to the region chr6:122.3-122.9 Mb (mm10), and ‘*Nanog* locus’ to the plotted region chr6:122.55-122.85 Mb of Figures 2-5. Orientation dependence was tested by dividing the window into 100 equal bins of 3 kb and comparing the median plus-strand and minus-strand response of each bin that contained integrations on both strands (44 bins; Pearson correlation; least-squares fit with 95% confidence band; Figure 2c). For Figure 2b, the fluorescence score was calculated separately for the 5′ and the 3′ SB ITR library (as described above; before averaging the two) and expressed as log_2_ fold-change over the baseline of the pool. Integrations mapped from both ITRs were compared by Pearson correlation, with one value per position and strand (for positions found in several pools, the call mapped from both ITRs with the most reads). The −45SE hopping screen was compared with the −5SE (*Nanog-mTurq*) hopping screen in 5-kb bins anchored at the *Nanog* promoter, retaining bins with at least two integrations in both screens (41 bins; Pearson r, Spearman ρ, and a least-squares fit with 95% confidence band; Figure 3c). For Figure 3f, the scores of the integrations in the Nanog locus that were present in both the mTurq2 and the GFP sort of the same pool were compared directly (n = 249; Pearson r, Spearman ρ, and a least-squares fit with 95% confidence band). Figure 1e combines the integrations of the three −5SE and three −45SE replicate pools, plotted in 5-kb bins; an integration found in several pools is counted once per pool. Reporter expression of the cassette exchange constructs (the full 2.6-kb −5SE, its 0.8-kb core, three tandem CTCF binding sites in either orientation, and combinations of these) in the SB launch site was measured by analytical FACS (as described under ‘Flow cytometry measurements’), normalized to the parental line carrying the full −5SE at its endogenous position, and is shown as mean ± SD between clones (Figure 5b; Table S4).

#### Calibration of the background correction for the minCMV-GFP screen

Because minCMV-GFP fluorescence was close to autofluorescence, fold-changes in this hopping screen were highly sensitive to the subtracted background. The autofluorescence measured in cells lacking GFP (365 a.u.) compressed the fold-change effects (see also ^86^). We therefore calibrated the background (floor) against allele-specific GFP RNA-seq of clonal lines carrying −5SE integrations (Methods section ‘Allele-specific RNA-seq’; Figure 6).

For each of the 15 clones with matching positions in the sort-seq data (3 near-WT and 12 *Nanog* TAD clones; Table S2), we took the median MFI of all integrations within ±1.5 kb of the clone’s integration site. The RNA-seq log_2_ fold-change was the DESeq2 estimate for total GFP counts relative to the Δ−5SE clones. For each candidate floor from 0 to 647 a.u. in 1-a.u. steps, we subtracted the floor from both the integration scores and the baseline (median of integrations outside the *Nanog* TAD) and recalculated log_2_ fold-changes, capping at a minimum of −6 log_2_ units.

We then computed the root-mean-square difference (RMSD) to the RNA-seq log_2_ fold-changes, assuming a one-to-one relationship (no fitted slope or intercept). The floor minimizing the RMSD (567 a.u.) was used for all minCMV-GFP fold-changes (Figure 3d-f). The 95% interval was estimated from 1,000 bootstrap resamplings of clones, and leaving out each clone in turn gave floors of 561-573 a.u. (median 566) and a leave-one-out RMSD of 0.57 log_2_ (0.53 in sample). Integrations scoring at or below the floor have no defined fold-change and were omitted (but were retained later to calculate the baseline median). Changing the floor alters the magnitude of the integration effects but not their rank order, and the overall shape of the landscape remained unchanged. All integrations within the Nanog TAD remained quantifiable with the revised floor, whereas 16 of the 470 integrations outside the TAD fell below it. The higher 567 a.u. floor should be read as an effective background correction, rather than a measured autofluorescence.

The dynamic ranges in Figure S1d were defined as the difference between the median log_2_ fold-change of integrations adjacent to the reporter (chr6:122,701,200-122,706,600) compared to the baseline, and for RNA-seq, as the difference between the medians of near-WT (n = 3) and Δ−5SE clones (n = 13). The 95% intervals were obtained with 1,000 bootstrap resamplings within each group.

#### pA-DamID

We adapted a previously published pipeline to process pA-DamID data ^31,84^. Reads were aligned to the mm10 mouse reference genome (release M23) ^85^. Allele-specific mapping was performed using the WASP toolkit ^87^, incorporating single-nucleotide polymorphism (SNP) data for CAST/EiJ and 129S1/Sv strains obtained from the Mouse Genomes Project ^88,89^. Each of the four clones with an ectopic −5SE integration was compared with the other pA-DamID clones pooled, using the allele on which the −5SE had integrated. For each comparison, the counts per GATC fragment of the replicates were summed, separately for the Dam-only and the antibody samples of the tested clone and of the pooled control clones. The log_2_ ratio of antibody over Dam-only counts (pseudocount of 30) was calculated in a sliding window of 75 GATC fragments (30-32 kb on average) and corrected for its dependence on the control profile with a LOESS fit. Domainograms were calculated in the same way, but with a pseudocount of 10, for 28 window sizes (about 31 kb to 1.2 Mb), and the difference between the control and the experimental values of each window was ranked against all fragments of the genome (highest and lowest 5% highlighted).

#### Allele-specific RNA-seq

Reads were aligned to the mouse genome (GRCm38/mm10) with HISAT2 ^90^, assigned to the 129/Sv and CAST/EiJ alleles with the WASP toolkit ^87^. Allele-specific analyses were restricted to autosomal genes, and counts of technical replicates of the same clones were summed. One clone was excluded from all analyses before testing, because it was not clonal: a subpopulation had retained the −5SE at its original position next to Nanog on the 129/Sv allele (Table S2). The near-WT group (n = 5) comprised the lines with the −5SE at its original position: the ancestral and the parental (pre-hopping) line and three clones in which the mobilized −5SE had re-integrated within 0.6 kb of its original position (Figure 6a,b; Table S2).

All expression tests were performed with DESeq2 ^59^ (Wald tests) on allele-level counts, unless stated otherwise. Dispersions were estimated from all genes with at least 10 allele-assigned reads in at least half of the clones of the model (about 10,500 genes). A single size factor was calculated per clone (median-of-ratios on the summed counts of both alleles) and applied to both alleles, to correct for sequencing depth between clones without altering relative expression differences between alleles. We fitted the model as ∼clone + allele + allele:group, where the ‘clone’ term absorbs differences in overall expression between clones, the ‘allele’ term captures the baseline 129/Sv:CAST/EiJ ratio in the reference set, and the ‘allele:group’ interaction term captures how this allelic ratio differs in the tested clone(s). This interaction term is reported as log_2_ fold-change in the 129/Sv:CAST/EiJ expression ratio, relative to a reference set of 13 clones in which the −5SE had re-integrated more than 1 Mb outside the Nanog TAD or had been lost from the genome (Table S2). In Figure 6a,b the tested group was the near-WT group. For each integration site (Figures 6c-f, 7 and Figure S3), a separate model gave the 129/Sv allele of the tested clone its own term, with the Δ−5SE clones (9 to 13 per site) as reference. Three further clones with an ectopic −5SE integration were tested as sites but not used as reference clones (Table S2): one lies within 1 Mb of the Nanog TAD, and two carry a duplication of (part of) chromosome 6, of the 129/Sv and of the CAST/EiJ allele, respectively, which can affect Nanog expression in trans. Chromosomal gains and losses were accounted for by supplying per-gene normalization factors to DESeq2.

Unless stated otherwise, p-values were adjusted for multiple testing with the Benjamini-Hochberg procedure. For the site-specific tests of Figures 6c,f and 7 and Figure S3, and following ^7^, we included only genes within ±1 Mb of an integration site in this correction. The adjustment was applied once to all integration site × gene pairs combined (566 allele-specific tests; 1,147 tests on total counts, among them the GFP reporter), rather than separately for each integration site. For Figure 6a,b, adjusted p-values were calculated over the genes within ±1 Mb of the native −5SE. Where shrunken fold-changes are shown (Figures 6c,f and 7 and Figure S3b,c), they were obtained with apeglm ^60^ via DESeq2’s lfcShrink. apeglm estimates the scale of its prior from the fold-changes it is given. Because the genes near a single integration site are too few for this estimate, we estimated the prior scale once, from all 566 allele-specific integration site × gene tests of the multiple-testing family (0.68 log_2_ units). Shrunken estimates were used for visualization, whereas p-values and adjusted p-values were obtained from the unshrunken DESeq2 Wald tests; all other fold-changes were not shrunken.

To compare mRNA and protein levels (Figure 6d,e), each clone with a re-integration site on chromosome 6 was matched to the sort-seq integrations mapping within ±1.5 kb of its site; the protein level is their median response and the mRNA level the DESeq2 log_2_ fold-change of Nanog (allele-specific counts) or GFP (total counts) of the clone relative to the Δ−5SE clones, from a model of all clones. Pearson and Spearman correlations were calculated over clones (n = 18 in Figure 6d and n = 15 in Figure 6e; 95% confidence intervals of r from the Fisher transformation); the lines are least-squares fits with 95% confidence bands. For Figure 6f, genes with a transcription start site within 250 kb of an integration site were tested (29 sites; the near-WT lines were not used), the baseline expression of a gene is its TPM on the allele that carries the −5SE in the Δ−5SE reference clones, and the line is fitted through the site × gene pairs that were significantly upregulated (padj < 0.05).

#### Published genomic datasets

We used several publicly available ChIP-seq datasets: H3K27ac in E14 mESCs in 2i (GSM1856426; ^42^), H3K4me3 and H3K36me3 in E14 mESCs in 2i (GSM590112 and GSM590120; ^43^), H3K27me3 in E14 mESCs (GSM2779214; ^61^), RAD21 in mESCs (GSE137272; ^45^) and CTCF in F121/9 cells (a replicate of the ChIP-seq of ^17^; GSE274894). CTCF motifs were called with MotifScan (v1.3.0) using the JASPAR matrix CTCF MA0139.1; motif orientation is the strand of the match.

For contact-based maps (Figures 1a and 7a-d) and promoter viewpoint-based analyses (Figure S3a,c) in ectopic loci, we used 2-kb resolution ICE-balanced Micro-C contacts from a deep mESC map (^41^; GSE286495).

ICE-balanced RCMC maps of RAD21-mAID mESCs (GSE207225; ^48^) in DMSO or auxin condition and of the parental line (all-capture panel, mm39) were used at 500-bp resolution.

#### Contact frequency and enhancer response

We used Region-Capture Micro-C (RCMC) data from mESCs carrying an auxin-inducible (mAID) degron on the cohesin subunit RAD21 (JM8.N4 background; ^48^), treated either with DMSO or with auxin (IAA) for 3 h to deplete RAD21 (GSM6281851 and GSM6281852). The DMSO-treated cells served as the wild-type (WT) reference. We verified that contacts with the Nanog promoter were nearly identical to those of the parental WT line from the same study (GSM6281849): Spearman ρ = 0.997 across the 416 integration sites, and the same correlation with enhancer activity (ρ = 0.81 vs 0.82). Contact maps were ICE-balanced at 500-bp resolution in mm39 and moved to the mm10 grid by a constant shift of 23,000 bp. From each map, we then extracted a virtual 4C profile, consisting of the contacts between a viewpoint at the Nanog promoter (three 500-bp bins centered on chr6:122,707,250, averaged) and every 500-bp bin within chr6:122,473,000-122,923,500 (mm10; the extent of the RCMC capture region). The viewpoint bins themselves were masked in the profiles, because contacts within a few hundred base pairs are dominated by ligation artefacts. Profiles were smoothed with a centered 7-bin (3.5-kb) rolling mean over the bins that have a value.

We decomposed the WT profile into three components: (1) the default distance decay, the expected contact at each distance from the viewpoint, estimated as the average contact frequency at each distance from the viewpoint across the capture region (locus-wide) of the WT map; (2) a cohesin-dependent component, the ratio of WT to IAA observed/expected (O/E); and (3) a cohesin-independent component, the IAA O/E. Because loop extrusion is lost in RAD21-depleted cells, contacts above or below that condition’s own expected decay curve reflect cohesin-independent interactions. We measured these as the IAA observed/expected (O/E) profile: the IAA profile divided by the IAA decay (Figure 4a, track 5). In WT cells, the O/E profile (WT profile divided by WT decay) contains both cohesin-dependent and cohesin-independent structure. Dividing the WT O/E by the IAA O/E removes the cohesin-independent part, leaving only the contribution of cohesin. We then combined this cohesin-dependent component with the decay function to obtain the “differential 4C” profile (Figure 4a, track 4). Contacts, decay and differential 4C were expressed as contact probability: divided by the WT expected contact at 2 kb from the viewpoint, so that this reference equals 1; values above 1 were set to 1 in the scatter plots (Figure 4b-e) but not in the tracks of Figure 4a. H3K27ac ChIP-seq (GSM1856426) was taken as the mean signal in a 500-bp bin centered around each integration site. To relate contact to enhancer activity (Figure 4b-g), each integration of the hopping screen was assigned the contact values of its bin and compared with its response by Spearman correlation (ρ).

#### Software and code availability

The RNA-seq and pA-DamID analyses were performed in R version 4.6.1 with DESeq2 version 1.52.0 ^59^ and apeglm 1.34.0 ^60^. The analysis code, including the processed per-integration and per-gene tables are available on GitHub (https://github.com/vansteensellab/enhancer_hopping_manuscript); the pA-DamID processing and domainogram scripts were adapted from those of ^31^. Sequencing data are available at GEO (GSE358724), and the FCS files and gating printouts of the cell sorts at Zenodo (10.5281/zenodo.24840934).

**Figure S1.**
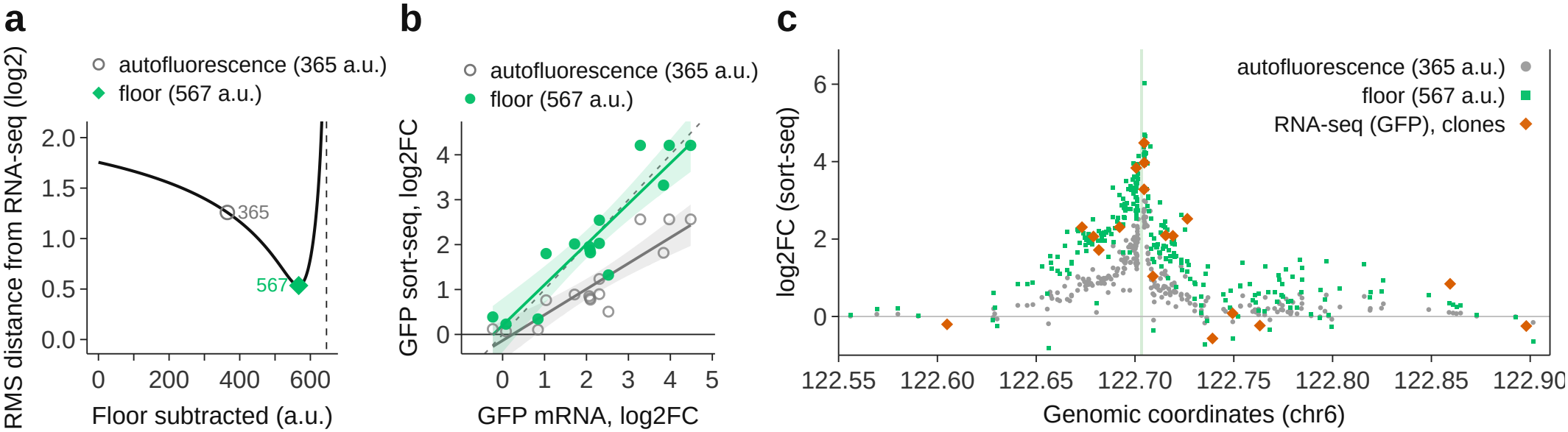
Calibration of the fluorescence floor in the minCMV-GFP sort-seq using RNA-seq as a reference. The low fluorescence of the minCMV-GFP reporter, close to the autofluorescence level, raised the possibility that the standard background correction of 365 a.u. (measured in cells lacking GFP) was insufficient. Given the potential for systematic biases in sort-seq-derived fluorescence estimates ^86^, RNA-seq measurements from 15 clones carrying enhancer integrations at distinct positions within the Nanog TAD were used as an independent reference to calibrate the fluorescence floor. These 15 clones (3 near-WT and 12 *Nanog* TAD clones) represent the subset of clones with RNA-seq measurements (Table S2; Figure S3; further analyzed in Figure 6) for which sort-seq integrations were available within ±1.5 kb of the corresponding enhancer integration site. RNA-seq fold-changes are relative to Δ−5SE clones (Figure S3); sort-seq fold-changes are relative to the median of integrations outside the Nanog TAD (Methods). (**a**) Root-mean-square difference (RMSD) between sort-seq and RNA-seq log_2_ fold-changes across the 15 clones, as a function of the floor subtracted from sort-seq fluorescence. The RMSD is minimal at 567 a.u. (diamond; RMSD = 0.53 log_2_; 95% bootstrap interval over clones: 542-585 a.u.), compared to 1.26 log_2_ at the measured autofluorescence of 365 a.u. (open circle). Leaving out each clone in turn gives floors of 561-573 a.u. (median 566 a.u.; RMSD of the left-out clones 0.57 log_2_). Because the floor was fitted on these clones, their agreement with the corrected sort-seq values in Figure 6e is a consistency check. The vertical dashed line marks the median fluorescence of integrations outside the Nanog TAD (646 a.u.). (**b**) Sort-seq versus RNA-seq log_2_ fold-changes for the 15 clones using the measured autofluorescence of 365 a.u. (open circles) or the calibrated floor of 567 a.u. (filled circles). RNA-seq values represent total GFP expression (DESeq2 estimate for total GFP counts) relative to Δ−5SE clones, while sort-seq values represent the median fold-change of integrations within ±1.5 kb of each clone’s integration site. Solid lines show least-squares fits with 95% confidence bands; the dotted line indicates the identity relationship (x = y). (**c**) Effect of the revised fluorescence correction on the measured minCMV-GFP expression by −5SE integrations in the Nanog TAD. Log2 fold-changes relative to integrations outside the Nanog TAD are shown using the measured autofluorescence of 365 a.u. (gray) or the calibrated 567 a.u. correction (green). RNA-seq fold-changes are shown at the corresponding integration sites (orange). The location of the GFP reporter is indicated by green shading.

**Figure S2.**
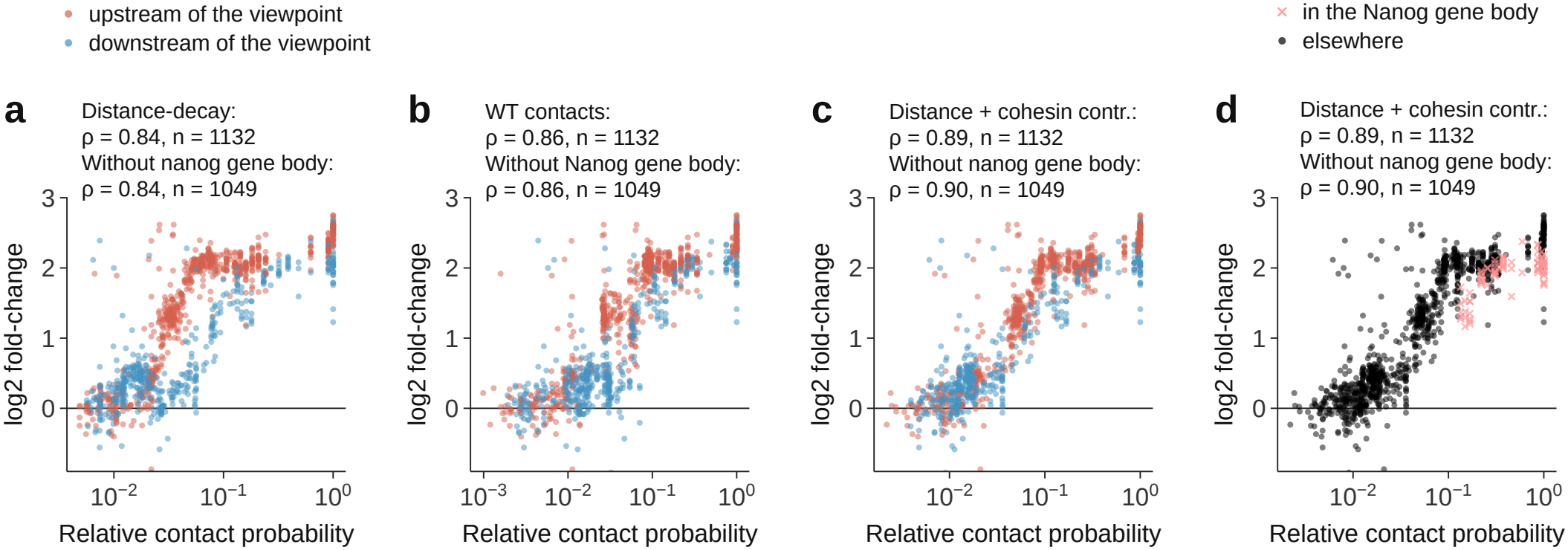
Relationship between enhancer activity, genomic distance, and chromatin contacts with the Nanog promoter for the −45SE. (**a–d**) Measured Nanog expression for −45SE integrations in the Nanog TAD against contact measures from the Nanog promoter (viewpoint chr6:122,707,250, 3 bins of 500 bp; 7-bin rolling mean; ICE-balanced); as for the −5SE integration in Figure 4b-e. Each point is one integration of the −45SE: 1,132 integrations in 885 unique positions (an integration found in more than one pool is plotted once per pool). The measured log_2_ fold-change of the integrations is shown against the distance decay (a), WT contacts (b), and the differential 4C (see methods), where integrations are colored based on their position relative to the Nanog promoter (c) or in the Nanog gene body (d). Spearman correlation (ρ) is shown across all integrations, and when excluding the integrations in the Nanog gene body.

**Figure S3.**
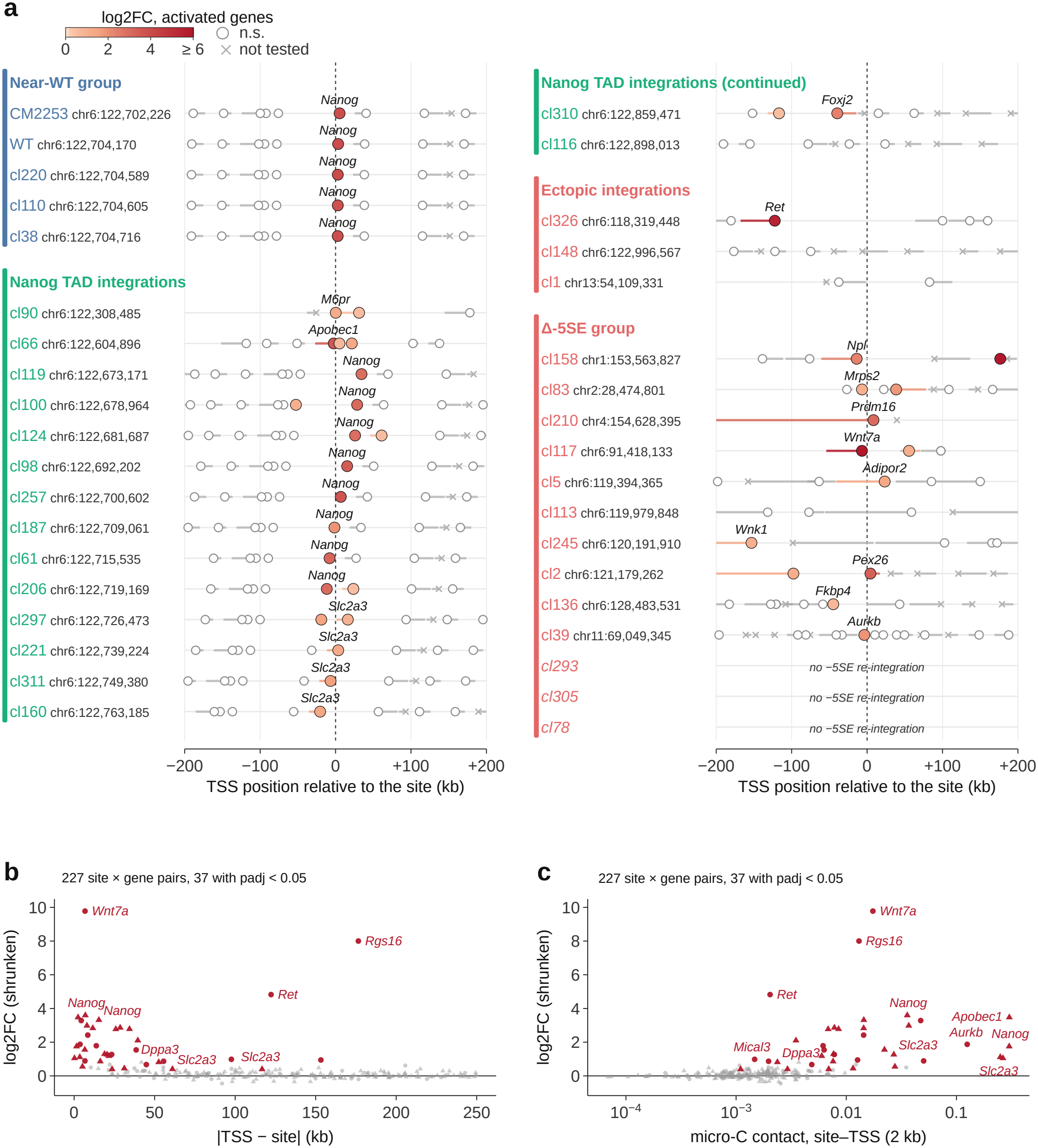
Clones with the −5SE re-integrated in the Nanog TAD or elsewhere in the genome. (**a**) Protein-coding genes within ±200 kb of each integration site; one lane per clone, divided across four groups: the near-WT group (5 lines with the −5SE at or close to its native position), the Nanog TAD integrations (integration sites at chr6:122.3-122.9 Mb), three other ectopic integrations that were not part of the Δ−5SE group (cl1, cl148 and cl326; cl148 lies 0.1 Mb beyond the *Nanog* TAD; Methods), and the Δ−5SE group (13 clones: ten with a −5SE re-integration at an ectopic site and three without re-integration in the genome). Circles indicate a TSS position relative to the insertion site (filled circle, significantly upregulated gene colored by log_2_ fold-change effect; empty circle, not significant; cross (×), too few allelic reads for statistical testing). (**b**) Allele-specific log_2_ fold-change of the enhancer allele (apeglm-shrunken) of every gene with a TSS within 250 kb of a site, plotted against the linear distance between TSS and site. Significantly upregulated genes are shown in red (padj < 0.05; n = 37 pairs, 23 at Nanog-TAD sites, 14 at ectopic sites). (**c**) As B, against the micro-C contact between the site and the TSS (2-kb resolution, ICE-balanced; ^41^). Effects are shown as allele-specific log_2_ fold-changes compared to the set of Δ−5SE reference clones (DESeq2 Wald test; the clone itself and any reference clone within 1 Mb of the site are left out of the reference). Benjamini-Hochberg adjustment was used across all integration site × gene pairs within ±1 Mb of the insertion sites, pooled over sites, to adjust p-values (see Methods).

**Figure S4.**
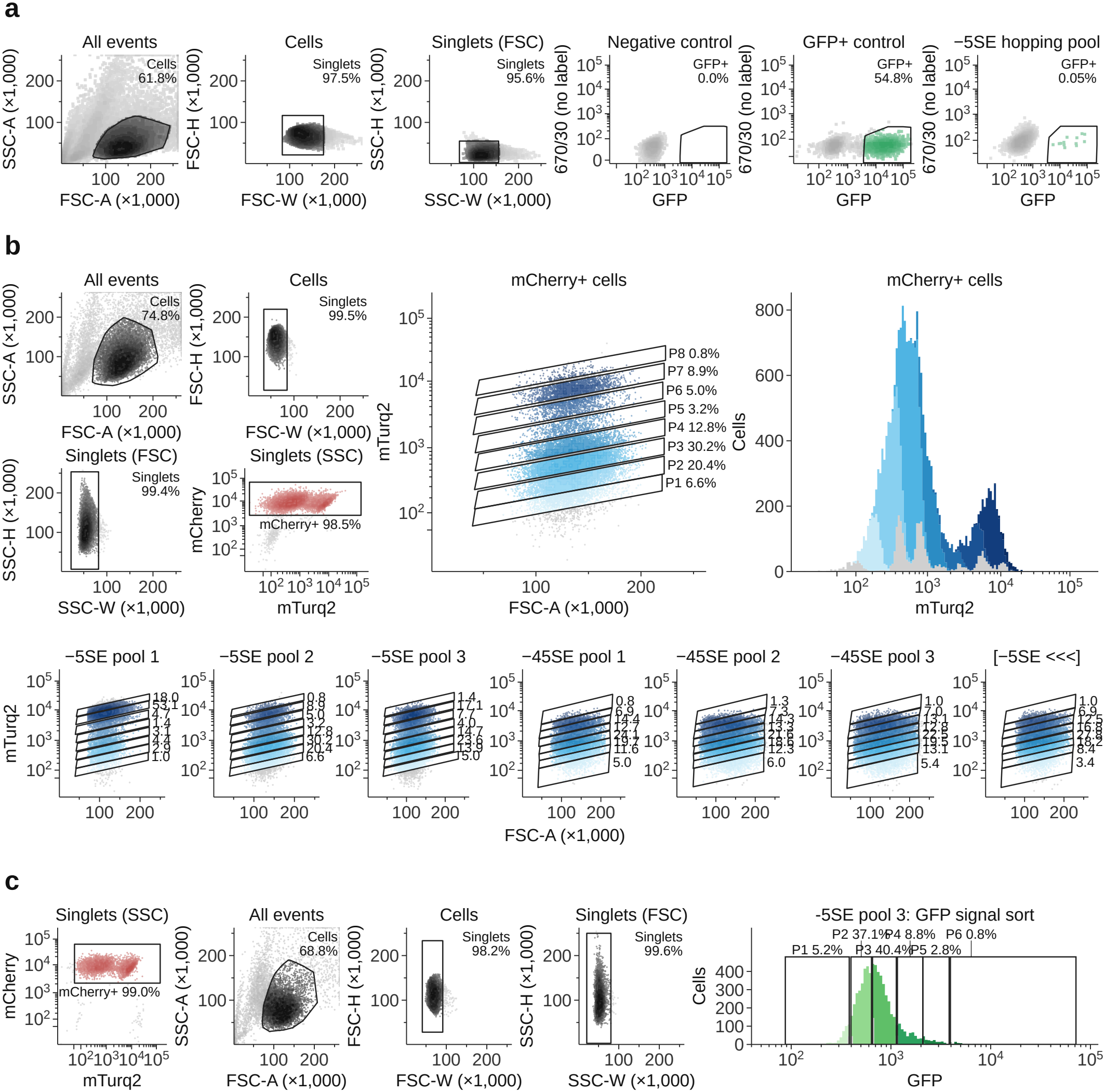
Gating of the FACS sorts: selection of hopped cells and sort-seq on mTurq2 and GFP. (**a**) Gating strategy for the selection of hopped cells by GFP, two days after transfection of pCAG-tTA2. Cells were gated on FSC-A against SSC-A, and single cells on FSC-W against FSC-H and then SSC-W against SSC-H. GFP-positive cells were sorted on GFP (488 nm laser, 530/30 nm) against an unused red channel (670/30 nm) to separate autofluorescence from GFP. The GFP gate is shown on a negative control, a GFP-positive control and a −5SE hopping pool (GFP+ cells: 0.0%, 54.8% and 0.05% of the single cells, respectively). (**b**) Gating strategy for the mTurq2-based sort-seq measurements. Left, gating of cells and single cells as in a; a wide gate on mCherry (Nanog-P2A-mCherry on the unmodified CAST allele; 561 nm laser, 610/20 nm; mCherry-positive cells in red) against mTurq2; and eight slanted gates (P1-P8) on mTurq2 against FSC-A, applied to the mCherry-positive cells. Right, mTurq2 histogram of the mCherry-positive cells (gray shows cells that fell outside the gates). Below, the P1-P8 gates of every mTurq2 sort: three replicate pools for the −5SE and the −45SE, and the pool with the 0.8-kb core followed by three CTCF-binding sites (the “−5SE <<<“ construct of Figure 5). (**c**) Gating strategy for GFP measurements. Left, the mCherry gate as in b (mCherry against mTurq2 of the single cells). Right, GFP histogram of the mCherry-positive cells, with the six gates P1-P6.

**Figure S5.**
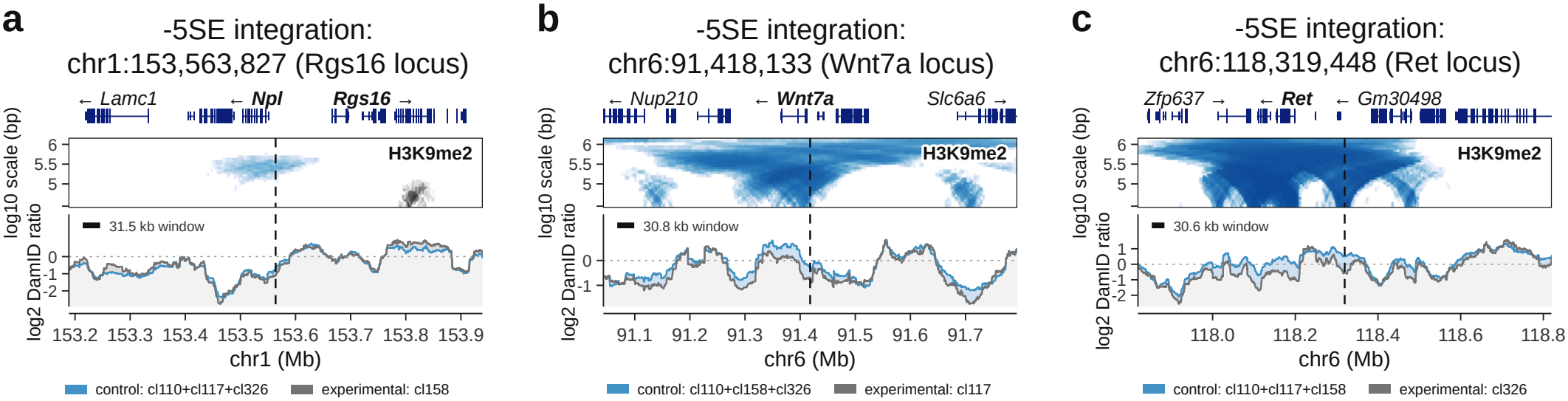
H3K9me2 at three −5SE integration sites. pA-DamID of H3K9me2 around the integration sites of cl158 (a), cl117 (b) and cl326 (c), plotted as in Figure 7. In each panel the clone carrying the integration (experimental, grey) is compared with the other clones in which H3K9me2 was profiled (pooled control, blue). From top to bottom: gene track; domainogram of the difference between control and integration clone over window sizes of ∼31 kb to ∼1.2 Mb (log_10_ scale in bp); log_2_ DamID ratio of the integration clone and the pooled controls, smoothed over 75 GATC fragments (bar, the width of this window in each region). Dashed line indicates the −5SE integration site.

## REFERENCES

1. Encode Project Consortium, Moore, J.E., Purcaro, M.J., Pratt, H.E., Epstein, C.B., Shoresh, N., Adrian, J., Kawli, T., Davis, C.A., Dobin, A., et al. (2020). Expanded encyclopaedias of DNA elements in the human and mouse genomes. Nature 583, 699–710. 10.1038/s41586-020-2493-4.

2. Gschwind, A.R., Mualim, K.S., Karbalayghareh, A., Sheth, M.U., Dey, K.K., Jagoda, E., Nurtdinov, R.N., Xi, W., Tan, A.S., Galante, J., et al. (2026). An encyclopedia of human enhancer-gene regulatory interactions. Nature 657, 179–190. 10.1038/s41586-026-10781-4.

3. Bower, G., and Kvon, E.Z. (2025). Genetic factors mediating long-range enhancer-promoter communication in mammalian development. Curr Opin Genet Dev 90, 102282. 10.1016/j.gde.2024.102282.

4. Iliadou, M., Haro, E., and Rada-Iglesias, A. (2026). Mechanisms and functional implications of long-range enhancer-dependent gene regulation. Nat Genet 58, 2104–2117. 10.1038/s41588-026-02721-9.

5. Papantonis, A., and Oudelaar, A.M. (2025). Mechanisms of Enhancer-Mediated Gene Activation in the Context of the 3D Genome. Annu Rev Genomics Hum Genet 26, 163–188. 10.1146/annurev-genom-120423-012301.

6. Fulco, C.P., Nasser, J., Jones, T.R., Munson, G., Bergman, D.T., Subramanian, V., Grossman, S.R., Anyoha, R., Doughty, B.R., Patwardhan, T.A., et al. (2019). Activity-by-contact model of enhancer-promoter regulation from thousands of CRISPR perturbations. Nat Genet 51, 1664–1669. 10.1038/s41588-019-0538-0.

7. Gasperini, M., Hill, A.J., McFaline-Figueroa, J.L., Martin, B., Kim, S., Zhang, M.D., Jackson, D., Leith, A., Schreiber, J., Noble, W.S., et al. (2019). A Genome-wide Framework for Mapping Gene Regulation via Cellular Genetic Screens. Cell 176, 377–390 e19. 10.1016/j.cell.2018.11.029.

8. Zuin, J., Roth, G., Zhan, Y., Cramard, J., Redolfi, J., Piskadlo, E., Mach, P., Kryzhanovska, M., Tihanyi, G., Kohler, H., et al. (2022). Nonlinear control of transcription through enhancer-promoter interactions. Nature 604, 571–577. 10.1038/s41586-022-04570-y.

9. Thomas, H.F., Feng, S., Haslhofer, F., Huber, M., Garcia Gallardo, M., Loubiere, V., Vanina, D., Pitasi, M., Stark, A., and Buecker, C. (2025). Enhancer cooperativity can compensate for loss of activity over large genomic distances. Mol Cell 85, 362–375 e9. 10.1016/j.molcel.2024.11.008.

10. Rinzema, N.J., Sofiadis, K., Tjalsma, S.J.D., Verstegen, M., Oz, Y., Valdes-Quezada, C., Felder, A.K., Filipovska, T., van der Elst, S., de Andrade Dos Ramos, Z., et al. (2022). Building regulatory landscapes reveals that an enhancer can recruit cohesin to create contact domains, engage CTCF sites and activate distant genes. Nat Struct Mol Biol 29, 563–574. 10.1038/s41594-022-00787-7.

11. Wu, Y., Li, J., Bartley-Dier, E.L., Pitts, C., and Cohen, B.A. (2025). Long-range massively parallel reporter assay reveals rules of distal enhancer-promoter interactions. bioRxiv, 2025.04.21.649048. 10.1101/2025.04.21.649048.

12. Valgardson, J., Swigut, T., and Wysocka, J. (2026). Regulation by partition predicts enhancer target selection in mammalian genomes. bioRxiv, 2026.10.23.761042. 10.64898/2026.10.23.761042.

13. Nora, E.P., Lajoie, B.R., Schulz, E.G., Giorgetti, L., Okamoto, I., Servant, N., Piolot, T., van Berkum, N.L., Meisig, J., Sedat, J., et al. (2012). Spatial partitioning of the regulatory landscape of the X-inactivation centre. Nature 485, 381–385. 10.1038/nature11049.

14. Dixon, J.R., Selvaraj, S., Yue, F., Kim, A., Li, Y., Shen, Y., Hu, M., Liu, J.S., and Ren, B. (2012). Topological domains in mammalian genomes identified by analysis of chromatin interactions. Nature 485, 376–380. 10.1038/nature11082.

15. Pachano, T., Haro, E., and Rada-Iglesias, A. (2022). Enhancer-gene specificity in development and disease. Development 149. 10.1242/dev.186536.

16. Yang, J.H., and Hansen, A.S. (2024). Enhancer selectivity in space and time: from enhancer-promoter interactions to promoter activation. Nat Rev Mol Cell Biol 25, 574–591. 10.1038/s41580-024-00710-6.

17. Eder, M., Moene, C.J.I., Dauban, L., Magnitov, M., Drayton, J., de Haas, M., Leemans, C., Verkuilen, M., de Wit, E., Hansen, A.S., and van Steensel, B. (2025). Functional maps of a genomic locus reveal confinement of an enhancer by its target gene. Science 389, eads6552. 10.1126/science.ads6552.

18. Eder, M., Moene, C.J.I., Kaagman, M., Braccioli, L., de Wit, E., and van Steensel, B. (2026). Effects of CTCF on the regulatory landscape of the mouse Sox2 locus. bioRxiv, 2026.03.16.711995.10.64898/2026.03.16.711995.

19. Brosh, R., Coelho, C., Ribeiro-Dos-Santos, A.M., Ellis, G., Hogan, M.S., Ashe, H.J., Somogyi, N., Ordonez, R., Luther, R.D., Huang, E., et al. (2023). Synthetic regulatory genomics uncovers enhancer context dependence at the Sox2 locus. Mol Cell 83, 1140–1152 e7. 10.1016/j.molcel.2023.02.027.

20. Hansen, K.L., Adachi, A.S., Braccioli, L., Kadvani, S., Boileau, R.M., Martinovic, M., Pokorny, B., Shah, R., Anderson, E.C., Zhang, K., et al. (2026). Synergy between regulatory elements can render cohesin dispensable for distal enhancer function. Science 391, eadt4221. 10.1126/science.adt4221.

21. Galouzis, C.C., and Furlong, E.E.M. (2022). Regulating specificity in enhancer-promoter communication. Curr Opin Cell Biol 75, 102065. 10.1016/j.ceb.2022.01.010.

22. Zunjarrao, S., and Gambetta, M.C. (2025). Principles of long-range gene regulation. Curr Opin Genet Dev 91, 102323. 10.1016/j.gde.2025.102323.

23. Zabidi, M.A., Arnold, C.D., Schernhuber, K., Pagani, M., Rath, M., Frank, O., and Stark, A. (2015). Enhancer-core-promoter specificity separates developmental and housekeeping gene regulation. Nature 518, 556–559. 10.1038/nature13994.

24. Martinez-Ara, M., Comoglio, F., van Arensbergen, J., and van Steensel, B. (2022). Systematic analysis of intrinsic enhancer-promoter compatibility in the mouse genome. Mol Cell 82, 2519–2531 e6. 10.1016/j.molcel.2022.04.009.

25. Martinez-Ara, M., Comoglio, F., and van Steensel, B. (2024). Large-scale analysis of the integration of enhancer-enhancer signals by promoters. Elife 12. 10.7554/eLife.91994.

26. Bergman, D.T., Jones, T.R., Liu, V., Ray, J., Jagoda, E., Siraj, L., Kang, H.Y., Nasser, J., Kane, M., Rios, A., et al. (2022). Compatibility rules of human enhancer and promoter sequences. Nature 607, 176–184. 10.1038/s41586-022-04877-w.

27. Dillon, N., Trimborn, T., Strouboulis, J., Fraser, P., and Grosveld, F. (1997). The effect of distance on long-range chromatin interactions. Mol Cell 1, 131–139. 10.1016/s1097-2765(00)80014-3.

28. Fukaya, T., Lim, B., and Levine, M. (2016). Enhancer Control of Transcriptional Bursting. Cell 166, 358–368. 10.1016/j.cell.2016.05.025.

29. Keng, V.W., Yae, K., Hayakawa, T., Mizuno, S., Uno, Y., Yusa, K., Kokubu, C., Kinoshita, T., Akagi, K., Jenkins, N.A., et al. (2005). Region-specific saturation germline mutagenesis in mice using the Sleeping Beauty transposon system. Nat Methods 2, 763–769. 10.1038/nmeth795.

30. Symmons, O., Uslu, V.V., Tsujimura, T., Ruf, S., Nassari, S., Schwarzer, W., Ettwiller, L., and Spitz, F. (2014). Functional and topological characteristics of mammalian regulatory domains. Genome Res 24, 390–400. 10.1101/gr.163519.113.

31. Dauban, L., Eder, M., de Haas, M., Franceschini-Santos, V.H., Yanez-Cuna, J.O., Martinovic, M., van Schaik, T., Leemans, C., Teunissen, H., Rademaker, K., et al. (2025). Interactions between the genome and the nuclear lamina are multivalent and cooperative. Nat Struct Mol Biol 32, 2335–2348. 10.1038/s41594-025-01655-w.

32. Whyte, W.A., Orlando, D.A., Hnisz, D., Abraham, B.J., Lin, C.Y., Kagey, M.H., Rahl, P.B., Lee, T.I., and Young, R.A. (2013). Master transcription factors and mediator establish super-enhancers at key cell identity genes. Cell 153, 307–319. 10.1016/j.cell.2013.03.035.

33. Blinka, S., Reimer, M.H., Jr., Pulakanti, K., and Rao, S. (2016). Super-Enhancers at the Nanog Locus Differentially Regulate Neighboring Pluripotency-Associated Genes. Cell Rep 17, 19–28. 10.1016/j.celrep.2016.09.002.

34. Agrawal, P., Blinka, S., Pulakanti, K., Reimer, M.H., Jr., Stelloh, C., Meyer, A.E., and Rao, S. (2021). Genome editing demonstrates that the −5 kb Nanog enhancer regulates Nanog expression by modulating RNAPII initiation and/or recruitment. J Biol Chem 296, 100189. 10.1074/jbc.RA120.015152.

35. Cuomo, M., Costabile, D., Della Monica, R., Buonaiuto, M., Trio, F., De Riso, G., Visconti, R., and Chiariotti, L. (2025). A specific pluripotency-associated eRNA controls Nanog locus by shaping the epigenetic landscape and stabilizing enhancer-promoter interaction. Nucleic Acids Res 53. 10.1093/nar/gkaf274.

36. Zhou, H.Y., Katsman, Y., Dhaliwal, N.K., Davidson, S., Macpherson, N.N., Sakthidevi, M., Collura, F., and Mitchell, J.A. (2014). A Sox2 distal enhancer cluster regulates embryonic stem cell differentiation potential. Genes Dev 28, 2699–2711. 10.1101/gad.248526.114.

37. Xie, L., Torigoe, S.E., Xiao, J., Mai, D.H., Li, L., Davis, F.P., Dong, P., Marie-Nelly, H., Grimm, J., Lavis, L., et al. (2017). A dynamic interplay of enhancer elements regulates Klf4 expression in naive pluripotency. Genes Dev 31, 1795–1808. 10.1101/gad.303321.117.

38. Novo, C.L., Javierre, B.M., Cairns, J., Segonds-Pichon, A., Wingett, S.W., Freire-Pritchett, P., Furlan-Magaril, M., Schoenfelder, S., Fraser, P., and Rugg-Gunn, P.J. (2018). Long-Range Enhancer Interactions Are Prevalent in Mouse Embryonic Stem Cells and Are Reorganized upon Pluripotent State Transition. Cell Rep 22, 2615–2627. 10.1016/j.celrep.2018.02.040.

39. Moene, C.J.I., Eder, M., Dauban, L., Yáñez-Cuna, J.O., Kocher, A.A., Eschauzier, L., Verkuilen, M., Franceschini-Santos, V.H., and van Steensel, B. (2026). Local chromatin, 3D genome folding and transposon cargo shape Sleeping Beauty transposition. bioRxiv, 2026.11.03.763895. 10.64898/2026.11.03.763895.

40. Gossen, M., and Bujard, H. (1992). Tight control of gene expression in mammalian cells by tetracycline-responsive promoters. Proc Natl Acad Sci U S A 89, 5547–5551. 10.1073/pnas.89.12.5547.

41. Jusuf, J.M., Yang, J.H., Toppen, J., Grosse-Holz, S., Gabriele, M., Mach, P., Flyamer, I.M., Zechner, C., Giorgetti, L., Mirny, L.A., and Hansen, A.S. (2026). Genome-wide absolute quantification of chromatin looping. Nat Struct Mol Biol 33, 1105–1114. 10.1038/s41594-026-01819-2.

42. Joshi, O., Wang, S.Y., Kuznetsova, T., Atlasi, Y., Peng, T., Fabre, P.J., Habibi, E.,Shaik, J., Saeed, S., Handoko, L., et al. (2015). Dynamic Reorganization of Extremely Long-Range Promoter-Promoter Interactions between Two States of Pluripotency. Cell Stem Cell 17, 748–757. 10.1016/j.stem.2015.11.010.

43. Marks, H., Kalkan, T., Menafra, R., Denissov, S., Jones, K., Hofemeister, H., Nichols, J., Kranz, A., Stewart, A.F., Smith, A., and Stunnenberg, H.G. (2012). The transcriptional and epigenomic foundations of ground state pluripotency. Cell 149, 590–604. 10.1016/j.cell.2012.03.026.

44. Stern, D.L. (2017). Tagmentation-Based Mapping (TagMap) of Mobile DNA Genomic Insertion Sites. bioRxiv, 037762. 10.1101/037762.

45. Justice, M., Carico, Z.M., Stefan, H.C., and Dowen, J.M. (2020). A WIZ/Cohesin/CTCF Complex Anchors DNA Loops to Define Gene Expression and Cell Identity. Cell Rep 31, 107503. 10.1016/j.celrep.2020.03.067.

46. Narita, T., Ito, S., Higashijima, Y., Chu, W.K., Neumann, K., Walter, J., Satpathy, S., Liebner, T., Hamilton, W.B., Maskey, E., et al. (2021). Enhancers are activated by p300/CBP activity-dependent PIC assembly, RNAPII recruitment, and pause release. Mol Cell 81, 2166–2182 e6. 10.1016/j.molcel.2021.03.008.

47. Sharon, E., Kalma, Y., Sharp, A., Raveh-Sadka, T., Levo, M., Zeevi, D., Keren, L., Yakhini, Z., Weinberger, A., and Segal, E. (2012). Inferring gene regulatory logic from high-throughput measurements of thousands of systematically designed promoters. Nat Biotechnol 30, 521–530. 10.1038/nbt.2205.

48. Goel, V.Y., Huseyin, M.K., and Hansen, A.S. (2023). Region Capture Micro-C reveals coalescence of enhancers and promoters into nested microcompartments. Nat Genet 55, 1048–1056. 10.1038/s41588-023-01391-1.

49. Mirny, L.A. (2011). The fractal globule as a model of chromatin architecture in the cell. Chromosome Res 19, 37–51. 10.1007/s10577-010-9177-0.

50. Polovnikov, K.E., Slavov, B., Belan, S., Imakaev, M., Brandao, H.B., and Mirny, L.A. (2023). Crumpled polymer with loops recapitulates key features of chromosome organization. Phys Rev X 13. 10.1103/physrevx.13.041029.

51. Banigan, E.J., and Mirny, L.A. (2020). Loop extrusion: theory meets single-molecule experiments. Curr Opin Cell Biol 64, 124–138. 10.1016/j.ceb.2020.04.011.

52. Davidson, I.F., and Peters, J.M. (2021). Genome folding through loop extrusion by SMC complexes. Nat Rev Mol Cell Biol 22, 445–464. 10.1038/s41580-021-00349-7.

53. Magnitov, M., and de Wit, E. (2024). Attraction and disruption: how loop extrusion and compartmentalisation shape the nuclear genome. Curr Opin Genet Dev 86, 102194. 10.1016/j.gde.2024.102194.

54. Fursova, N.A., and Larson, D.R. (2024). Transcriptional machinery as an architect of genome structure. Curr Opin Struct Biol 89, 102920. 10.1016/j.sbi.2024.102920.

55. Aboreden, N.G., and Blobel, G.A. (2026). Transcription factors as drivers of 3D enhancer-promoter interactions. Curr Opin Struct Biol 99, 103299. 10.1016/j.sbi.2026.103299.

56. Sanborn, A.L., Rao, S.S., Huang, S.C., Durand, N.C., Huntley, M.H., Jewett, A.I., Bochkov, I.D., Chinnappan, D., Cutkosky, A., Li, J., et al. (2015). Chromatin extrusion explains key features of loop and domain formation in wild-type and engineered genomes. Proc Natl Acad Sci U S A 112, E6456–6465. 10.1073/pnas.1518552112.

57. de Wit, E., Vos, E.S., Holwerda, S.J., Valdes-Quezada, C., Verstegen, M.J., Teunissen, H., Splinter, E., Wijchers, P.J., Krijger, P.H., and de Laat, W. (2015). CTCF Binding Polarity Determines Chromatin Looping. Mol Cell 60, 676–684. 10.1016/j.molcel.2015.09.023.

58. Davidson, I.F., Barth, R., Zaczek, M., van der Torre, J., Tang, W., Nagasaka, K., Janissen, R., Kerssemakers, J., Wutz, G., Dekker, C., and Peters, J.M. (2023). CTCF is a DNA-tension-dependent barrier to cohesin-mediated loop extrusion. Nature 616, 822–827. 10.1038/s41586-023-05961-5.

59. Love, M.I., Huber, W., and Anders, S. (2014). Moderated estimation of fold change and dispersion for RNA-seq data with DESeq2. Genome Biol 15, 550. 10.1186/s13059-014-0550-8.

60. Zhu, A., Ibrahim, J.G., and Love, M.I. (2019). Heavy-tailed prior distributions for sequence count data: removing the noise and preserving large differences. Bioinformatics 35, 2084–2092. 10.1093/bioinformatics/bty895.

61. Hojfeldt, J.W., Laugesen, A., Willumsen, B.M., Damhofer, H., Hedehus, L., Tvardovskiy, A., Mohammad, F., Jensen, O.N., and Helin, K. (2018). Accurate H3K27 methylation can be established de novo by SUZ12-directed PRC2. Nat Struct Mol Biol 25, 225–232. 10.1038/s41594-018-0036-6.

62. de Wit, E., Braunschweig, U., Greil, F., Bussemaker, H.J., and van Steensel, B. (2008). Global chromatin domain organization of the Drosophila genome. PLoS Genet 4, e1000045. 10.1371/journal.pgen.1000045.

63. Brueckner, L., Zhao, P.A., van Schaik, T., Leemans, C., Sima, J., Peric-Hupkes, D., Gilbert, D.M., and van Steensel, B. (2020). Local rewiring of genome-nuclear lamina interactions by transcription. EMBO J 39, e103159. 10.15252/embj.2019103159.

64. van Schaik, T., Vos, M., Peric-Hupkes, D., Hn Celie, P., and van Steensel, B. (2020). Cell cycle dynamics of lamina-associated DNA. EMBO Rep 21, e50636. 10.15252/embr.202050636.

65. Hosogane, M., Funayama, R., Shirota, M., and Nakayama, K. (2016). Lack of Transcription Triggers H3K27me3 Accumulation in the Gene Body. Cell Rep 16, 696–706. 10.1016/j.celrep.2016.06.034.

66. Streubel, G., Watson, A., Jammula, S.G., Scelfo, A., Fitzpatrick, D.J., Oliviero, G., McCole, R., Conway, E., Glancy, E., Negri, G.L., et al. (2018). The H3K36me2 Methyltransferase Nsd1 Demarcates PRC2-Mediated H3K27me2 and H3K27me3 Domains in Embryonic Stem Cells. Mol Cell 70, 371–379 e5. 10.1016/j.molcel.2018.02.027.

67. Cookis, T., Lydecker, A., Sauer, P., Kasinath, V., and Nogales, E. (2025). Structural basis for the inhibition of PRC2 by active transcription histone posttranslational modifications. Nat Struct Mol Biol 32, 393–404. 10.1038/s41594-024-01452-x.

68. Kokubu, C., Horie, K., Abe, K., Ikeda, R., Mizuno, S., Uno, Y., Ogiwara, S., Ohtsuka, M., Isotani, A., Okabe, M., et al. (2009). A transposon-based chromosomal engineering method to survey a large cis-regulatory landscape in mice. Nat Genet 41, 946–952. 10.1038/ng.397.

69. Jensen, C.L., Chen, L.F., Swigut, T., Crocker, O.J., Yao, D., Bassik, M.C., Ferrell, J.E., Jr., Boettiger, A.N., and Wysocka, J. (2025). Long-range regulation of transcription scales with genomic distance in a gene-specific manner. Mol Cell 85, 347–361 e7. 10.1016/j.molcel.2024.10.021.

70. Oh, S., Shao, J., Mitra, J., Xiong, F., D’Antonio, M., Wang, R., Garcia-Bassets, I., Ma, Q., Zhu, X., Lee, J.H., et al. (2021). Enhancer release and retargeting activates disease-susceptibility genes. Nature 595, 735–740. 10.1038/s41586-021-03577-1.

71. Topfer, S.K., Feng, R., Huang, P., Ly, L.C., Martyn, G.E., Blobel, G.A., Weiss, M.J., Quinlan, K.G.R., and Crossley, M. (2022). Disrupting the adult globin promoter alleviates promoter competition and reactivates fetal globin gene expression. Blood 139, 2107–2118. 10.1182/blood.2021014205.

72. Bateman, J.R., and Johnson, J.E. (2022). Altering enhancer-promoter linear distance impacts promoter competition in cis and in trans. Genetics 222. 10.1093/genetics/iyac098.

73. Koska, M., Nagano, M., Swigut, T., Boettiger, A.N., Hansen, A.S., and Wysocka, J. (2026). Promoter strength and position govern promoter competition through transcript-dependent insulation. Nat Genet 58, 1928–1940. 10.1038/s41588-026-02691-y.

74. Erokhin, M., Davydova, A., Parshikov, A., Studitsky, V.M., Georgiev, P., and Chetverina, D. (2013). Transcription through enhancers suppresses their activity in Drosophila. Epigenetics Chromatin 6, 31. 10.1186/1756-8935-6-31.

75. Cinghu, S., Yang, P., Kosak, J.P., Conway, A.E., Kumar, D., Oldfield, A.J., Adelman, K., and Jothi, R. (2017). Intragenic Enhancers Attenuate Host Gene Expression. Mol Cell 68, 104–117 e6. 10.1016/j.molcel.2017.09.010.

76. Venkatesh, S., Smolle, M., Li, H., Gogol, M.M., Saint, M., Kumar, S., Natarajan, K., and Workman, J.L. (2012). Set2 methylation of histone H3 lysine 36 suppresses histone exchange on transcribed genes. Nature 489, 452–455. 10.1038/nature11326.

77. Noguchi, S., Arakawa, T., Fukuda, S., Furuno, M., Hasegawa, A., Hori, F., Ishikawa-Kato, S., Kaida, K., Kaiho, A., Kanamori-Katayama, M., et al. (2017). FANTOM5 CAGE profiles of human and mouse samples. Sci Data 4, 170112. 10.1038/sdata.2017.112.

78. Arnold, C.D., Zabidi, M.A., Pagani, M., Rath, M., Schernhuber, K., Kazmar, T., and Stark, A. (2017). Genome-wide assessment of sequence-intrinsic enhancer responsiveness at single-base-pair resolution. Nat Biotechnol 35, 136–144. 10.1038/nbt.3739.

79. Tan, Y., Ray, J., Sheth, M.U., Doughty, B.R., Greenleaf, W.J., and Engreitz, J.M. (2026). Intrinsic promoter responsiveness dictates sensitivity to transcriptional activation by enhancers. bioRxiv, 2026.06.25.734173. 10.64898/2026.06.25.734173.

80. Saxena, M., Roman, A.K.S., O’Neill, N.K., Sulahian, R., Jadhav, U., and Shivdasani, R.A. (2017). Transcription factor-dependent ‘anti-repressive’ mammalian enhancers exclude H3K27me3 from extended genomic domains. Genes Dev 31, 2391–2404. 10.1101/gad.308536.117.

81. Vernimmen, D., Lynch, M.D., De Gobbi, M., Garrick, D., Sharpe, J.A., Sloane-Stanley, J.A., Smith, A.J., and Higgs, D.R. (2011). Polycomb eviction as a new distant enhancer function. Genes Dev 25, 1583–1588. 10.1101/gad.16985411.

82. Mates, L., Chuah, M.K., Belay, E., Jerchow, B., Manoj, N., Acosta-Sanchez, A., Grzela, D.P., Schmitt, A., Becker, K., Matrai, J., et al. (2009). Molecular evolution of a novel hyperactive Sleeping Beauty transposase enables robust stable gene transfer in vertebrates. Nat Genet 41, 753–761. 10.1038/ng.343.

83. Schep, R., Brinkman, E.K., Leemans, C., Vergara, X., van der Weide, R.H., Morris, B., van Schaik, T., Manzo, S.G., Peric-Hupkes, D., van den Berg, J., et al. (2021). Impact of chromatin context on Cas9-induced DNA double-strand break repair pathway balance. Mol Cell 81, 2216–2230 e10. 10.1016/j.molcel.2021.03.032.

84. Manjon, A.G., Manzo, S.G., Prekovic, S., Potgeter, L., van Schaik, T., Liu, N.Q., Flach, K., Peric-Hupkes, D., Joosten, S., Teunissen, H., et al. (2023). Perturbations in 3D genome organization can promote acquired drug resistance. Cell Rep 42, 113124. 10.1016/j.celrep.2023.113124.

85. Frankish, A., Diekhans, M., Ferreira, A.M., Johnson, R., Jungreis, I., Loveland, J., Mudge, J.M., Sisu, C., Wright, J., Armstrong, J., et al. (2019). GENCODE reference annotation for the human and mouse genomes. Nucleic Acids Res 47, D766–D773. 10.1093/nar/gky955.

86. Peterman, N., and Levine, E. (2016). Sort-seq under the hood: implications of design choices on large-scale characterization of sequence-function relations. BMC Genomics 17, 206. 10.1186/s12864-016-2533-5.

87. van de Geijn, B., McVicker, G., Gilad, Y., and Pritchard, J.K. (2015). WASP: allele-specific software for robust molecular quantitative trait locus discovery. Nat Methods 12, 1061–1063. 10.1038/nmeth.3582.

88. Keane, T.M., Goodstadt, L., Danecek, P., White, M.A., Wong, K., Yalcin, B., Heger, A., Agam, A., Slater, G., Goodson, M., et al. (2011). Mouse genomic variation and its effect on phenotypes and gene regulation. Nature 477, 289–294. 10.1038/nature10413.

89. Doran, A.G., Wong, K., Flint, J., Adams, D.J., Hunter, K.W., and Keane, T.M. (2016). Deep genome sequencing and variation analysis of 13 inbred mouse strains defines candidate phenotypic alleles, private variation and homozygous truncating mutations. Genome Biol 17, 167. 10.1186/s13059-016-1024-y.

90. Kim, D., Paggi, J.M., Park, C., Bennett, C., and Salzberg, S.L. (2019). Graph-based genome alignment and genotyping with HISAT2 and HISAT-genotype. Nat Biotechnol 37, 907–915. 10.1038/s41587-019-0201-4.

